# Fourier Monte Carlo Simulations of Membrane Shape Mechanics and Protein-Mediated Membrane Remodeling

**DOI:** 10.64898/2026.12.01.770456

**Authors:** Ramachandra M. Bhaskara, Jürgen Köfinger

**Affiliations:** Frankfurt Institute for Advanced Studies, Ruth-Moufang-Straße 1, 60438, Frankfurt am Main, Germany; Cluster of Excellence: SubCellular Architecture of Life (SCALE), Goethe University Frankfurt, Frankfurt am Main, Germany; International Max Planck Research School on Cellular Biophysics, Max-von-Laue-Straße 3, Frankfurt am Main 60438, Germany; Max-Planck Institute of Biophysics, Department of Theoretical Biophysics, Max-von-Laue-Straße 3, Frankfurt am Main 60438, Germany

**Author notes:** Electronic mail.

## Abstract

Thermal shape fluctuations of fluid lipid membranes encode bilayer elasticity and provide a direct route to understanding mechanical response, membrane foldability, and curvature-mediated remodeling. However, sampling membrane shapes under periodic boundary conditions remains challenging because area constraints, long-wavelength undulations, spontaneous curvature, and protein–curvature coupling must be treated without introducing boundary artifacts, mesh-dependent effects, or excessive particle-level degrees of freedom. Here, we study a Monge-gauge fluid membrane patch with periodic boundaries, controlled excess area, tunable bulk spontaneous curvature, and localized protein curvature fields. We represent the membrane height field *h*(*x, y*) as a real-valued 2D Fourier series and perform Monte Carlo (MC) sampling directly in Fourier coefficient space using the nonlinear Helfrich Hamiltonian with metric and measure corrections. This reduced representation enforces periodicity by construction, provides explicit control over the accessible fluctuation modes, and enables efficient Boltzmann sampling of membrane morphologies. We validate the MC sampler against flat-membrane fluctuation spectra and controlled area and tension limits, demonstrate relaxation of diverse initial shapes toward the slowest low-*q* modes, and show how reference restraints preserve prescribed morphologies. We model membrane-remodeling proteins by a protein-specific localized isotropic spontaneous-curvature field and quantify the resulting annular membrane-curvature response and its spatial attenuation. At the protein level, we disentangle curvature sensing from induction, quantify membrane-mediated interactions between two mobile proteins, and show how protein density and saturating-occupancy curvature-field overlap drive protein sorting and collective membrane remodeling. This work establishes Fourier-space MC sampling as a compact and physically transparent framework for connecting continuum membrane theory to mesoscale biological membrane remodeling.

## I. INTRODUCTION

Continuum membrane elasticity provides a compact physical language for connecting bilayer shape, thermal fluctuations, and material parameters. Biological membranes are nanometer-thick fluid sheets, and at length scales larger than the bilayer thickness, their mesoscopic morphology can often be modeled as a 2D elastic surface embedded in 3D space. Canham and Helfrich formalized this view for lipid bilayers, where the dominant energetic cost of deformation arises from curvature^1,2^. Subsequent statistical-mechanical treatment established this Hamiltonian as the standard continuum theory for equilibrium membrane morphologies, vesicle shape transitions, curvature stresses, and fluctuation spectra^3–6^. This formulation is useful because equilibrium membranes are governed by statistical shape ensembles rather than by a single deterministic minimum-energy configuration. At finite temperature, thermal undulations populate an ensemble of membrane conformations. In the nearly-planar small-slope limit, these fluctuations naturally resolve into Fourier modes with an effective stiffness^3,7,8^. Thus, the same continuum theory links observed membrane morphologies, fluctuation spectra, and elastic constants across vesicles, supported membranes, isolated patches, and particle simulations with periodic boundary conditions (PBCs)^9,10^.

Excess area and spontaneous curvature are central control variables in biological membrane remodeling because bilayers are far easier to bend than to stretch^2,11^. The true membrane area (*A*) can exceed the projected frame area (*A*_*p*_) due to thermal or mechanically induced undulations, and this excess area stores slack that can be released under tension, redistributed among wavelengths, or converted into large-scale shape changes^11–13^. In experiments and simulations, this distinction underlies the differences among microscopic area constraints, the internal real-area multiplier *σ*, the mechanical frame tension *τ*, and the fluctuation tension inferred from height spectra, all of which can affect how a membrane responds to perturbation^9,12,13^. Spontaneous curvature is equally important because it coarse-grains and embodies leaflet asymmetry, lipid shape, asymmetric protein adsorption/insertion, and protein scaffolding into a preferred local curvature *C*_0_(**r**)^6,14,15^. Membrane remodeling factors, including curvature-generating and curvature-sensing proteins and embedded asymmetric inclusions^16–18^, can act as sources of local curvature bias, altering the membrane free-energy landscape^19^. E.g., curved surfaces of Bin/Amphiphysin/Rvs-like domain scaffolds, amphipathic helix-containing proteins, Reticulons, and crowded peripheral and transmembrane proteins drive large-scale membrane remodeling by imposing preferred curvature fields^20^, stabilizing curved membrane intermediates, and sorting onto membrane regions whose curvature matches their intrinsic geometry^14,15,18,21^. A simulation framework that varies both excess area and spontaneous curvature can therefore probe not only generic soft-matter membrane physics but also test physical mechanisms by which membrane proteins couple chemical identity, copy number, and spatial organization^17^ to emergent mesoscale morphology^22–24^.

Simulating membranes with fixed or nearly fixed area under PBCs is challenging because the physically relevant constraints are global, nonlinear, and ensemble-dependent. Although particle-based molecular dynamics resolves molecular packing, hydrophobic effects, lipid diffusion, and protein–lipid contacts, large-amplitude membrane undulations relax slowly. Typically, long-wavelength modes require large boxes, and imposing PBCs discretizes the accessible wave vectors, thereby coupling the apparent fluctuation spectrum to frame tension and finite-size effects^6,9^. Triangulated-surface and mesh-based MC methods overcome these limitations, avoid molecular details, and have been highly successful for vesicles and fluid surfaces. However, they require numerical choices regarding mesh connectivity, vertex moves, link flips, self-avoidance, curvature discretization, and constraint enforcement, which, if not carefully controlled, directly influence bending forces and fluctuation spectra^10,25^. Monge-gauge lattice simulations of periodic membranes make the height field explicit and provide direct access to Fourier modes. However, constraining the true membrane area is nontrivial because the real-area element, 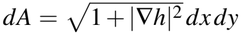 is nonlinear in the local slopes. As a result, a fixed or harmonically restrained real area couples Fourier modes that would otherwise be independent in the small-slope approximation^12,13^. Area-constrained sampling of periodic membranes is therefore a useful test problem: the method must preserve the intended statistical ensemble, enforce periodic geometry, reproduce Helfrich fluctuation scaling where applicable, and diagnose deviations arising from nonlinear area coupling, discretization, or finite sampling.

Several studies have already established Fourier-space and Monge-gauge approaches for membrane fluctuations and membrane–protein coupling. Fourier-space dynamic simulations demonstrated efficient treatment of long-wavelength membrane modes and their coupling to cytoskeletal structures^26,27^. MC and hybrid simulations further showed that inclusions can modify fluctuation spectra and diffuse in response to local membrane curvature^28–31^. Analytical work also established membrane-mediated interactions between curved inclusions, including tension-dependent repulsion and attraction on tensionless membranes^32^.

Direct MC sampling in Fourier-coefficient space is motivated by the fact that PBCs, Monge-gauge height fields, and Helfrich fluctuation theory are naturally expressed in reciprocal space^33,34^. Sampling the real sine–cosine coefficients directly therefore targets the collective degrees of freedom that dominate membrane roughness, avoids proposing many strongly correlated local height moves, and gives immediate access to mode amplitudes, dominant wavelengths, and fluctuation spectra^26,33,35^. The representation also embeds

PBC exactly, permits analytic derivatives for curvature evaluation, and reduces the state vector to a controlled set of Fourier modes whose resolution can be increased systematically by Fourier truncation^36,37^. Wave-vector-dependent proposal tuning further provides a way to reduce the slow sampling of long-wavelength modes^38^. Unlike particle-based simulations^16,17,39,40^, the method does not spend extensive computational effort on explicit lipid and solvent degrees of freedom^41,42^, and unlike triangulated-membrane MC^25,43,44^, it avoids mesh-connectivity updates and curvature estimates on irregular local stencils while retaining a direct route to nonlinear Helfrich energies, area constraints, and spatially varying spontaneous-curvature fields^6,10,13^.

Here we develop and test a Fourier-space MC implementation for a periodic membrane patch represented in the Monge gauge, with explicit control over bending rigidity, Fourier resolution, real-area constraints, internal area multiplier, frame tension, and bulk or localized protein-induced spontaneous curvature. Trial moves perturb the active Fourier coefficients, reconstruct the membrane surface, compute analytic derivatives, evaluate the nonlinear area element and associated Helfrich bending energy, and accept or reject states with a Metropolis criterion. Validation tests recover the flat-membrane fluctuation spectrum, the controlled area behavior, and relaxation from distinct initial shapes. By modeling remodeling proteins as a localized single isotropic Gaussian curvature field, we quantify the annular membrane-curvature response and its spatial attenuation. We then distinguish curvature sensing from induction, determine the membrane-mediated potential of mean force between two mobile proteins carrying localized curvature fields, and characterize density-dependent protein sorting and collective remodeling. This study establishes the height-coefficient sampling method as a compact reduced representation for studying membrane morphologies and protein–membrane coupling under PBCs.

## II. THEORETICAL FRAMEWORK

### A. Model geometry and degrees of freedom

We model a single fluid membrane patch as a single-valued height field *h*(*x, y*) in the Monge gauge^6,34,45^, with periodic boundary conditions in the fixed projected membrane plane along box lengths *L*_*x*_ and *L*_*y*_ (**Fig. 1a**). The projected frame area is *A*_*p*_ = *L*_*x*_*L*_*y*_. It is fixed in fixed-frame simulations; when isotropic frame-tension-controlled sampling is enabled, *A*_*p*_ is sampled through isotropic box-area moves. The surface embedding is

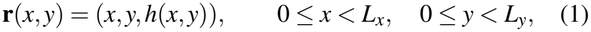

with

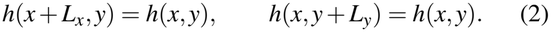

**FIG. 1.**
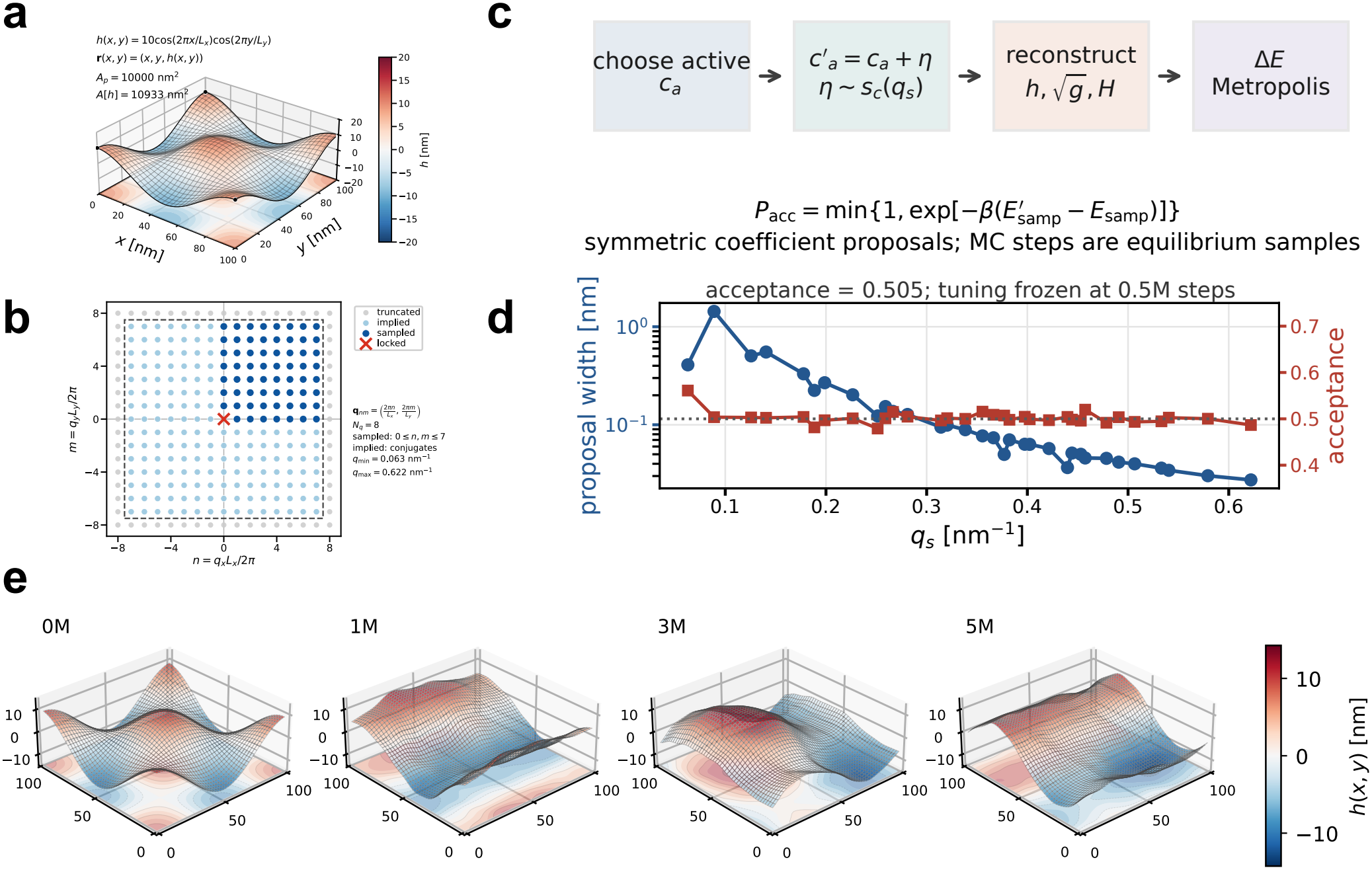
Fourier-space representation and MC simulations of a periodic Monge-gauge membrane. (**a**) A single-valued height field, *h*(*x,y*), over a fixed projected periodic frame represents the membrane patch, **r**(*x, y*) = (*x, y, h*(*x, y*)). An example analytic starting surface is shown (wireframe colored by local height) with projected area *A*_*p*_ = *L*_*x*_*L*_*y*_ = 10^4^ nm^2^, and real area *A*[*h*] = 10933 nm^2^. (**b**) Periodic boundary conditions discretize reciprocal space into **q**_*nm*_ = (2*πn*/*L*_*x*_, 2*πm*/*L*_*y*_). For *N*_*q*_ = 8, the retained non-negative reciprocal-index pairs satisfy 0 ≤*n, m*≤7; negative-index partners are implied by the real-valued constraint on *h*(*x, y*), while truncated modes are shown in gray. The constant height mode is locked because it only shifts the mean membrane height. (**c**) A coefficient-space MC update selects an active coefficient *c*_*a*_, proposes 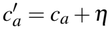 using a symmetric proposal with shell-dependent width *s*_*c*_(*q*_*s*_), reconstructs *h*, 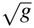, and *H*, and evaluates the sampled-energy change before applying the Metropolis criterion. The sampled energy *E*(**X**) is the sum of the enabled Hamiltonian and includes the nonlinear membrane terms and the metric-measure contribution *E*_mme_. (**d**) Shell-dependent proposal widths and acceptance fractions as a function of shell wavevector *q*_*s*_. The widths are tuned toward a target acceptance of 0.5 during the burn-in phase, resulting in a mean acceptance of 0.505. (**e**) Representative height-field snapshots from the MC simulation at 0, 1, 3, and 5 × 10^6^ MC steps. The trajectory starts from the periodic cosine-product surface and shows relaxation to long-wavelength buckling modes.

We denote the MC state by **X**. The primary membrane degrees of freedom are the active Fourier coefficients that define the height field,

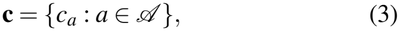

where *A* denotes the set of active real Fourier-basis coefficients after removing locked or redundant basis functions. When curvature-generating proteins are included, the state can also contain their projected lateral coordinates **R**_*p*_ = (*X*_*p*_,*Y*_*p*_) and, for multi-type or swap-enabled simulations, their type labels *τ*_*p*_

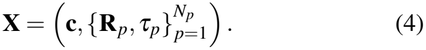

For homogeneous single-type protein simulations, the type labels and associated protein parameters are fixed. For fixed-protein or membrane-only control simulations, we omit the corresponding inactive variables from the sampled state. In practice, the height degrees of freedom **c** are a finite, nonredundant real sine–cosine Fourier representation of the periodic surface: PBCs discretize the allowed wave vectors, inactive or redundant modes are omitted, modes above the grid Nyquist cutoff are excluded, and all geometric derivatives are evaluated analytically from the retained basis (See Appendix A).

### B. Hamiltonian and energy functional

The Monge gauge is coupled to statistical mechanics by assigning each height field *h*(*x, y*), and, when present, each protein configuration, an elastic energy that defines the Boltzmann weight sampled by the MC procedure. We use the Canham–Helfrich description, in which the dominant energetic cost for a fluid membrane comes from bending the surface away from its preferred curvature^1–3,6,10^. The continuum Hamiltonian is

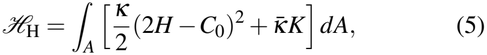

where *H* is mean curvature, *K* is Gaussian curvature, *κ* is bending rigidity 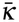 is the Gaussian modulus, and *C*_0_ is the total spontaneous curvature. In the current MC implementation, the sampled energy is

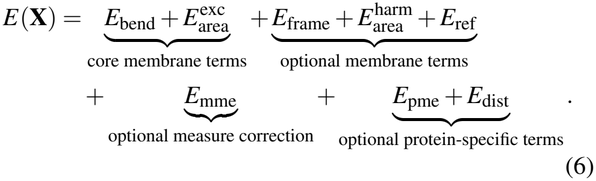

Terms that are not enabled in a given simulation are set to zero. Hard area limits and hard protein-exclusion conditions are imposed by rejecting invalid trial states before the Metropolis test rather than by adding an energy penalty.

The bending term is the mean-curvature elastic cost from the Helfrich model:

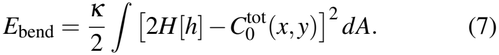

For the Monge surface used here, 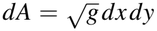 with 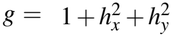(see Appendix B), so

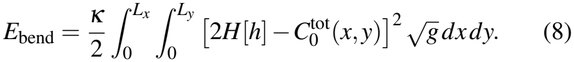

This term penalizes deviations of the local curvature 2*H* from the preferred spontaneous-curvature field. The sign convention for *H* is defined such that positive *C*_0_ favors positive-height caps (see Appendix B). In protein-free simulations, 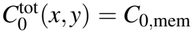 for flat-membrane controls, *C*_0,mem_ = 0. For simulations with proteins, the localized curvature field is added to *C*_0,mem_. Thus, protein coupling enters through the preferred curvature in *E*_bend_, rather than as a separate additive protein energy.

The Gaussian-curvature contribution, 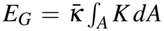, is omitted from the MC acceptance energy. For a periodic Monge gauge with fixed topology,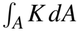 is topologically constant by the Gauss–Bonnet theorem^6,34^ and does not affect relative Boltzmann weights. We therefore record *K*(*x, y*) only as a diagnostic geometric field.

The linear excess-area contribution is

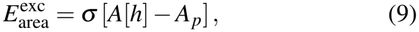

where *A*[*h*] is the instantaneous real membrane area and *A*_*p*_ =*L*_*x*_*L*_*y*_ is the projected frame area. Here, *σ* is the internal area-multiplier coefficient conjugate to excess real area, and is distinct from both the frame tension and the fluctuation tension inferred from height spectra^12,13^. Positive *σ* penalizes excess real area, while negative *σ* favors excess area and can destabilize long-wavelength modes if not regularized by other constraints.

The projected-frame contribution is

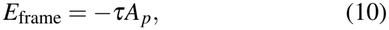

where *τ* is the frame tension conjugate to the projected area. Positive *τ* favors expansion of the projected frame. For a fixed projected box, *E*_frame_ is constant during shape moves; when isotropic box-area moves are enabled, it contributes directly to the Metropolis energy difference. In isotropic frame-tension-controlled sampling, *A*_*p*_ is itself sampled by isotropic box-area moves. Both *L*_*x*_ and *L*_*y*_, together with Δ*x*, Δ*y*, Fourier wave numbers, and mobile projected protein coordinates are rescaled consistently while the grid-node counts remain fixed. All active energy and measure terms are reevaluated for the trial box.

When harmonic real-area control is enabled, the corresponding restraint is

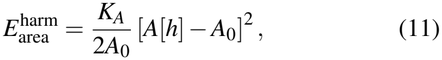

where *A*_0_ is the target real area and *K*_*A*_ is an effective area-compressibility modulus. This term restrains the sampled real area around *A*_0_.

The three area terms act on different quantities. In a fixed box, *E*_frame_ is constant because *A*_*p*_ is fixed. The term 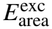 applies a linear multiplier to the real membrane area, whereas 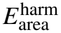 confines the real area around *A*_0_. When both real-area terms are enabled, they combine to give an effective harmonic rest area *A*_0_(1 −*σ* /*K*_*A*_). Therefore, the nominal area target must be interpreted together with the values of *σ* and *K*_*A*_. For box-area moves, *A*_0_ remains fixed while *E*_frame_ = −*τA*_*p*_ enters the Metropolis criterion, and the projected area is sampled explicitly.

When a reference height field is used, the optional shape-restraint energy is

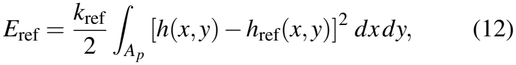

where *k*_ref_ is the reference-shape force constant. This term biases the membrane towards a prescribed shape while retaining fluctuations around that reference.

When enabled, the Monge metric-measure correction is included as an additional membrane metric-entropy term (See Appendix B)

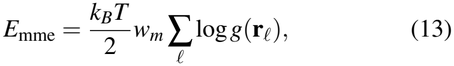

where 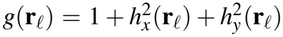 is evaluated at the nodes **r**_*l*_ of the projected grid, and *w*_*m*_ is the quadrature weight associated with the retained-mode convention. This term accounts for the Monge-gauge metric contribution to the membrane measure within the truncated representation^13^.

For mobile proteins sampled with a uniform real-area prior, the corresponding projected-coordinate measure correction contributes a protein metric-entropy term (See Appendix B)

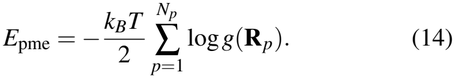

Here *g*(**R**_*p*_) is the same local metric factor evaluated at the protein position by bilinear interpolation of log *g* from the surrounding periodic grid nodes. Each protein contributes a unit weight to *E*_pme_, in contrast to the membrane weight *w*_*m*_. This term is the direct change-of-measure correction for sampling protein coordinates in the projected plane while assigning a uniform prior over the real membrane area. By default, this protein measure correction is active for mobile protein coordinates under the real-area prior and is zero for fixed protein patterns or projected-area protein priors.

For two mobile proteins, an optional harmonic distance restraint is

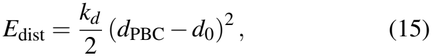

where *d*_PBC_ is the minimum-image protein separation and *d*_0_ is the target distance. Hard protein-exclusion violations are rejected before the Metropolis test and do not contribute an additive energy.

This energy functional (Eq. 6) defines the Metropolis target for Fourier-space MC simulations. The active real Fourier coefficients, and, when present, the protein coordinates, are updated with symmetric proposals; coefficient widths are tuned by wavenumber shell during burn-in and then held fixed during production (See Appendix C). Appendix D describes implementation details, including numerical inputs, recorded observables, Fourier-mode diagnostics, proposal tuning, and trajectory outputs.

### C. Localized spontaneous-curvature coupling

Localized isotropic curvature-generating proteins are represented as prescribed, projected-coordinate spontaneous-curvature fields added to the uniform membrane spontaneous curvature^6,19^. For protein *p* at projected position **R**_*p*_ = (*X*_*p*_,*Y*_*p*_), with **r** = (*x, y*), the peak-normalized periodic Gaussian footprint is

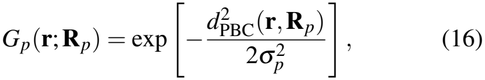

where *d*_PBC_ is the minimum-image distance in the projected periodic plane and *σ*_*p*_ is the footprint width. We interpret the isotropic Gaussian footprint as a smooth coarse-grained spontaneous-curvature field that captures the local curvature preference imposed by a membrane-associated protein while averaging over orientation, anisotropy, and structural details^20,23,40^, consistent with molecular simulations and experiments on membrane-remodeling proteins^16,17^. For the homogeneous implementation used here, the combined protein-induced spontaneous-curvature field is constructed from overlapping Gaussian footprints. Let *C*_sat_ > 0 denote the maximum magnitude of the combined protein-induced curvature. It is independent of the single-protein amplitude and can therefore be varied separately. In all simulations reported here, we use the default *C*_sat_ = |*C*_0,prot_|. For *C*_0,prot_ = 0, the protein-induced field is set identically to zero. For *C*_0,prot_ ≠0, we define

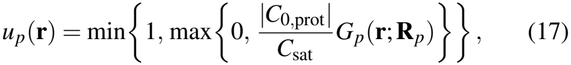

where *u*_*p*_(**r**) ∈ [0, 1] is the dimensionless local occupancy weight of protein *p*. With this default, the prefactor is unity and *u*_*k*_ = *G*_*k*_. Overlapping footprints, therefore, combine sub-additively and never exceed the curvature magnitude of a single protein. The combined protein-induced field is

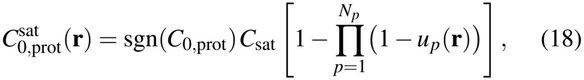

and the total spontaneous curvature entering the Helfrich energy is

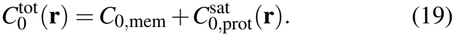

Because finite protein footprints and steric crowding limit the local curvature that can be generated at high surface coverage, overlapping Gaussian curvature fields are combined using a bounded saturating-occupancy rule, providing a phenomenological coarse-grained description motivated by established protein-crowding and membrane-remodeling mechanisms^18,19,46^. Thus, protein coupling acts through the local preferred curvature in the Helfrich term; in the saturating-occupancy model, overlap produces a bounded, non-additive curvature-field interaction rather than a separate pair potential.

Different simulation limits are obtained by freezing or sampling different degrees of freedom under this same Hamiltonian. In the sensing limit, *h*(*x, y*) is fixed, and protein positions are sampled on a prescribed curvature landscape. In the induction limit, protein positions are fixed, and the membrane Fourier coefficients are sampled. Fully coupled simulations sample both membrane shape and protein positions, with protein translations attempted according to the configured protein-move probability.

## III. COMPUTATIONAL DETAILS

### A. Simulation implementation, common parameters and runs

We ran all simulations using parameter files that specify the projected membrane geometry, Fourier cutoff, elastic constants, area-control mode, optional frame-tension-controlled sampling, MC settings, random seed, and optional protein and measure-correction parameters (see Appendix D). Unless otherwise stated, production runs were set up in a square periodic frame *L*_*x*_ = *L*_*y*_ = 100 nm, with grid spacing Δ*x* = Δ*y* = 1 nm. Fourier nodes are truncated at *N*_*q*_ = 8 in both directions^47^, and *κ* = 20 *k*_*B*_*T* ^3,9^. Fourier coefficient moves, and proposal-width modes were selected as specified for each run; when enabled, the mode-dependent proposal widths *s*_*c*_(*q*) were tuned during burn-in and held fixed during production. For harmonic area-restraint simulations, we used *K*_*A*_ = 61 *k*_B_*T* /nm^2^ and 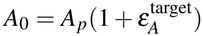 For the curvature-coupling runs, the internal real-area multiplier was *σ* = 0.61 *k*_*B*_*T* /nm^2^, with *K*_*A*_ = 61 *k*_*B*_*T* /nm^2^ and a target excess area specified through the harmonic area restraint. Because both terms are present, the effective harmonic rest area is shifted by the factor 1 −*σ* /*K*_*A*_ = 0.99. The frame tension *τ* was zero for fixed-frame runs and was specified separately when isotropic frame-tension-controlled sampling was used. The different simulations used in this study, including their associated parameters, variables, and run-times, are listed (**Table S1** and **Table S2**).

### B. Protein curvature-coupling, sensing, induction, and collective remodeling

For a single isotropic protein field, we sampled the membrane Fourier coefficients while varying *C*_0,prot_, *σ*_*p*_, and the membrane excess-area conditions. The response was quantified from annular averages of 2*H*(*r*), membrane height, and curvature attenuation.

Curvature sensing and induction were distinguished using fixed membrane/mobile-protein, fixed-protein/mobile-membrane, fully coupled, and weakly shape-restrained coupled simulations^48^. Protein-site enrichment was quantified as

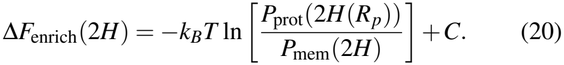

Here, *P*_prot_(2*H*(*R*_*p*_)) is the distribution of curvature values 2*H*(**R**_*p*_) sampled at protein positions, whereas *P*_mem_(2*H*) is the distribution over the complete membrane.

For two mobile proteins, the minimum-image separation was sampled with optional harmonic distance restraints, and the membrane-mediated PMF was obtained from unbiased or reweighted separation histograms,

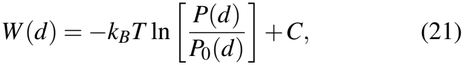

where *P*_0_(*d*) is the geometric reference distribution generated from uniformly sampled relative positions in the periodic box subject to the protein-exclusion condition. For simulation setups with multiple proteins used for measuring protein sorting, curvature enrichment, and collective remodeling, we used fully coupled membrane and protein moves using the saturating-occupancy curvature field defined in Eqs. 17–18. Both the PMF computations and the many-protein simulations used the frame-tension term *E*_frame_ =− *τA*_*p*_ together with isotropic projected-area moves, with *τ* = 0. The simulation parameters, sampled variables, random seeds, and sampling times are listed (**Table S1** and **Table S2**).

### C. Use of AI-assisted tooling

We used OpenAI’s GPT-based tools and Codex to assist with code development, workflow organization, scripting, and internal consistency checks. We did not use these tools to generate physical models, numerical results, or scientific conclusions. We inspected and verified all simulation protocols, parameter files, code changes, figure scripts, and quantitative analyses.

## IV. RESULTS

### A. Fourier representation and Monge-gauge membranes

Each membrane configuration is represented as a periodic Monge-gauge height field over a fixed projected frame (**Fig. 1a**). The analytic surface illustrates that the real membrane area *A*[*h*] exceeds the projected area *A*_*p*_ = *L*_*x*_*L*_*y*_ once out-of-plane undulations are present. Imposing periodic boundary conditions (PBCs) discretizes reciprocal space into modes **q**_*nm*_ = (2*πn*/*L*_*x*_, 2*πm*/*L*_*y*_), of which a finite retained subset is selected. The retained non-negative index pairs and their symmetry-related modes are shown in the reciprocal-space map (**Fig. 1b**).

For each retained index pair (*n, m*), the real-valued height field is expanded in four cosine-sine basis families, with degenerate sine modes excluded on the coordinate axes (see Appendix A, B; **Fig. S1a**). The implementation supports single-coefficient, *q*-shell, and global proposal classes (**Fig. S1b**). For an active coefficient *c*_*a*_, we use a symmetric single-coefficient proposal whose width depends on the magnitude of the associated *q*-shell^36,41^ (see Appendix C). The proposed coefficients are reconstructed into *h*(*x, y*), after which the metric factor 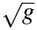, curvature fields *H*(*x, y*), and membrane energy *E*[*h*] are evaluated before applying the Metropolis criterion (**Fig. 1c**).

We tune the proposal widths during the initial sampling stage toward a target acceptance ≈0.5 and freeze them after the burn-in period for production sampling. The resulting shell-dependent proposal widths vary systematically across *q*_*s*_, decreasing at larger *q*_*s*_, while the corresponding acceptance rates remain close to the target value of 0.5 (**Fig. 1d**). As an illustrative trajectory, simulations using these tuned proposal widths show the initially prescribed sinusoidal membrane relaxing into a fluctuating periodic state, with late-time configurations dominated by low-order buckling modes oriented along either the *x*- or *y*-direction (**Fig. 1e**). Additional quantitative tests established that the implemented MC code efficiently samples Fourier coefficients, reproduces the expected flat-membrane elastic limits and thermodynamic observables, and captures controlled responses to excess area and membrane spontaneous curvature, providing a validated foundation for the simulations that follow (see Appendix E; **Figs. S1– S6** and **Texts S1–S3**).

### B. Relaxation and preservation of membrane morphologies

We first examined how membrane conformations evolve when simulations are initialized from distinct periodic height fields evolved under the same membrane Hamiltonian. We considered five starting states under PBCs: a flat membrane (control), a sinusoidal mode, a saddle, a localized Gaussian bump, and a Gaussian ridge (see Appendix F). Representative trajectories show that initially distinct surfaces with imposed initial heights decay rapidly (**Fig. 2a**). All systems develop thermally fluctuating morphologies under the common harmonic real-area restraint.

**FIG. 2.**
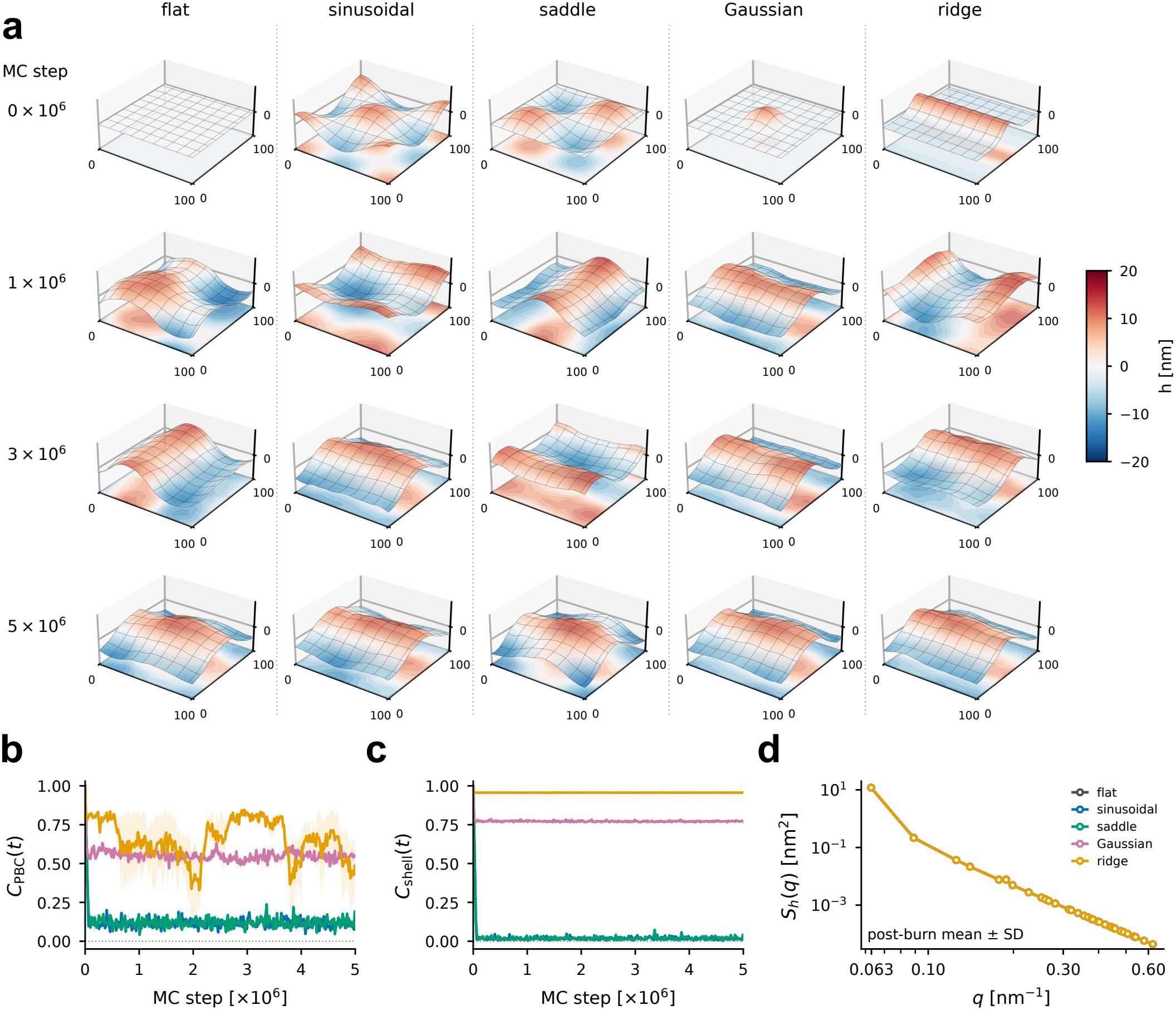
Relaxation of distinct initial membrane morphologies. (**a**) Representative height-field snapshots for five periodic initial shapes relaxing. Columns show flat, sinusoidal, saddle, Gaussian-bump, and ridge initial states; rows show 0, 1, 3, and 5 × 10^6^ MC steps. All five systems are simulated with identical elastic parameters, Fourier truncation, target excess area, *C*_0,mem_ = 0, and with 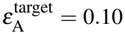. (**b**) Ove4rlap with the initial shape measured by the periodic-boundary-corrected real-space correlation, *C*_PBC_(*t*), obtained by maximizing the normalized height-field overlap over translations within the periodic box. (**c**) Initial-shape memory measured by the Fourier-shell correlation, *C*_shell_(*t*), comparing the normalized shell-power vector *P*_*s*_(*t*) = ∑ _*a*∈*s*_ *w*_*a*_*c*_*a*_(*t*)^2^ with its initial value. Individual curves show means over three independent replicates, and shaded bands denote the SEM; the flat initial state is omitted because its zero-height reference does not define a normalized correlation (for panels **b** and **c**). (**d**) Radially averaged height-fluctuation spectra, *S*_*h*_(*q*), for the five initial states. Curves show the post-burn-in mean, and shaded bands denote the SD across the three seeds, showing close agreement in the late-time shell-averaged fluctuation amplitudes.

We quantified initial-morphology retention/similarity using two complementary measures: the periodic-boundary-corrected real-space correlation, *C*_PBC_(*t*), measuring the overlap between the instantaneous height field and the initial shape after accounting for translations within the periodic box, and the shell correlation, *C*_shell_(*t*), which compares the unit-normalized vector of Fourier-mode power among the retained *q*-shells with the corresponding distribution of the initial configuration. Both quantities are normalized overlaps with the initial configuration, where *C*_PBC_ maximizes the overlap over periodic grid translations only; *C*_shell_ depends only on the power in each *q*-shell and therefore measures spectral overlap (see **Text S4**). The sinusoidal and saddle initializations rapidly lose both real-space and shell-power similarity, whereas the Gaussian bump and Gaussian ridge retain a measurable late-time overlap (**Fig. 2b–c**). Further, the Gaussian bump and the Gaussian ridge are already geometrically close to the dominant single-mode buckling morphology. Their residual overlap is consistent with continued occupation of the same buckling basin. The corresponding late-time height spectra, *S*_*h*_(*q*), overlap over the retained *q*-range, consistent with convergence of the radially averaged fluctuation amplitudes within the finite sampling window (**Fig. 2d**). Thus, the simulations show common area-controlled fluctuation statistics while showing finite-time initialization dependence through the phase and orientation of the slowest low-*q* modes.

We next introduced a harmonic reference potential, *E*_ref_, to test whether we could deliberately restrain the initial morphologies. These simulations used the same model and the same target excess area, but *E*_ref_ biased the membrane toward its initial height field. We found that the restrained trajectories preserve the prescribed morphologies (**Fig. S7a**), while the corresponding *C*_PBC_ and *C*_shell_ correlations remain elevated for the non-flat starting states (**Fig. S7b–c**). The restraint therefore directly preserves the initial shape, in contrast to the spontaneous relaxation observed without *E*_ref_. It redistributes the physical energy components *E*_bend_, 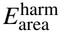, and *E*_mme_ relative to the unrestrained baseline. The decomposition of each physical membrane-energy component relative to the corresponding unrestrained simulation is strongly shape-dependent and dominated by the bending-energy shifts, *E*_bend_ (**Fig. S7d**). Both 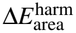 and Δ*E*_mme_ are small, with the latter slightly negative, indicating only a weak redistribution of the sampled configurations under the restraint. Flat, sinusoidal, saddle, and Gaussian references require substantially larger energetic penalties because the restraint opposes relaxation toward the preferred buckled morphology, whereas the ridge is comparatively inexpensive to maintain as it already closely resembles that morphology.

### C. Membrane response to localized spontaneous curvature

To isolate the membrane response to a single membrane remodeling protein, we imposed an isotropic Gaussian spontaneous-curvature field *C*_0,prot_(*r*) on a nominally flat periodic membrane background. This design tests the sign, localization, radial decay, and amplitude of the induced curvature response. The localized deformation 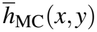 generated by the imposed *C*_0,prot_ > 0 field provides the geometric reference for the curvature analysis (**Fig. 3a**). The corresponding curvature has the imposed positive sign and remains localized around the protein. The near circular contours indicate a predominantly radial response (**Fig. 3b**). The annular profiles show that 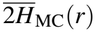 follows the radial form of *C*_0,prot_(*r*) but is slightly attenuated, whereas the spectrum-calibrated prediction 2*H*_pred_(*r*) captures the main radial response (**Fig. 3c**).

**FIG. 3.**
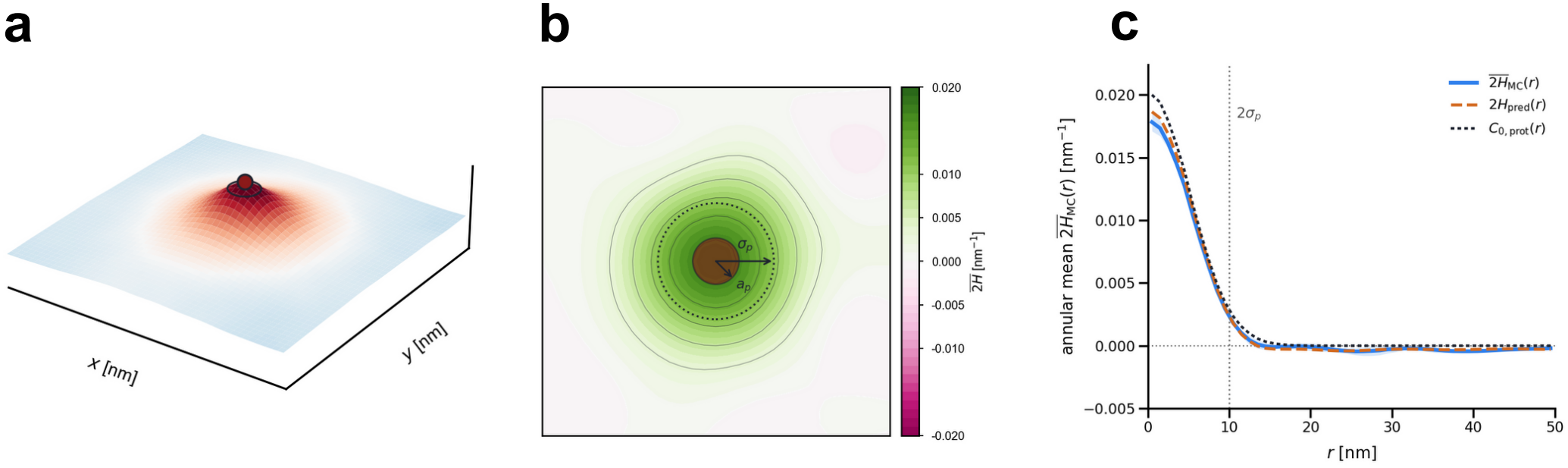
Localized protein-induced spontaneous curvature induces an annular membrane response. (**a**) Ensemble-averaged membrane height field 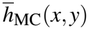 around a membrane protein (red sphere) modeled using an imposed Gaussian spontaneous-curvature field *C*_0,prot_(*r*) = *C*_0,prot_ exp 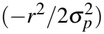. The protein footprint with *C*_0,prot_ = 0.02 nm^−1^ and the characteristic width *σ*_*p*_ = 5 nm is centered on the membrane before averaging. (**b**) Corresponding ensemble-averaged sampled mean-curvature field 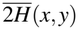, showing an isotropic response around the protein. (c) Annular radial profiles of the imposed Gaussian spontaneous-curvature field *C*_0,prot_(*r*) (dotted black line), the MC response 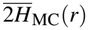 (solid blue line with S.D.), and the spectrum-calibrated linear-response prediction 2*H*_pred_(*r*) (dashed orange line).

We varied the imposed curvature amplitude *C*_0,prot_, protein footprint width *σ*_*p*_, and target excess-area fraction 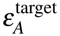 to test the robustness of the response and determine its spectral origin (**Fig. S8a**). We find that the annular membrane response varies with the imposed curvature amplitude |*C*_0,prot_|, footprint width *σ*_*p*_, and excess-area fraction *ε*_*A*_. At fixed *σ*_*p*_ and *ε*_*A*_, the central membrane curvature follows the sign of the imposed field, while its amplitude depends on |*C*_0,prot_| (**Fig. S8a**). Increasing *σ*_*p*_ broadens the response and shifts spectral weight toward lower *q* with stronger attenuation. Increasing *ε*_*A*_ relaxes the area constraint, allowing the membrane to follow *C*_0,prot_(*r*) more closely, reducing the compensating outer response (**Fig. S8a**). The weak negative halo outside the protein footprint is consistent with the compensating curvature predicted by periodic linear response, where the absence of a *q* = 0 curvature mode requires the positive central response to be balanced by negative curvature elsewhere (**Fig. S8a**).

Computation of the spectrum-calibrated response provides a mode-resolved description of how the membrane transmits the imposed curvature field. To interpret the radial attenuation in terms of membrane mechanics, we decompose the imposed field into Fourier modes and calibrate the effective restoring coefficient *σ*_eff_ from the far-field fluctuation spectrum.

The transfer function *T* (*q*) = *κq*^2^/[*κq*^2^ + *σ*_eff_] attenuates the long-wavelength components of 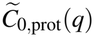, while higher-*q* components are transmitted more efficiently (**Fig. S8b**). For the representative condition (**Fig. 3c**), the real-space residual quantifies the remaining deviation between the sampled response and the spectrum-calibrated prediction (**Fig. S8c**). We find that it remains very small relative to the curvature signal, indicating good agreement with the calibrated radial response. Further, the small angular anisotropy *A*(*r*) of MC sampled curvature demonstrates that the response remains predominantly radial, with weak deviations due to the periodic grid, finite Fourier representation, and strong radial gradients near the protein footprint (**Fig. S8d**).

### D. Curvature sensing and induction limits

To disentangle curvature sensing from curvature induction, we explored four simulation regimes that selectively control protein mobility and membrane deformability (**Fig. 4a**). This design separates preferential sampling of pre-existing curvature from membrane deformation induced by the protein’s imposed spontaneous-curvature field. We therefore established four sampling protocols: a fixed membrane with a mobile protein (sensing), a weakly restrained membrane with a mobile protein (weak restraint), a mobile membrane with a mobile protein (fully coupled), and a mobile membrane with a fixed protein (induction). The weak-restraint protocol allows fluctuations around a reference height field, whereas the fully coupled and induction protocols impose no shape restraint. Each protocol was tested using flat and periodic sinusoidal membrane backgrounds. These backgrounds test the influence of pre-existing curvature under the same are-controlled mobile-membrane protocol. We performed several MC simulations using proteins with three distinct *C*_0,prot_ = [−0.02, 0.00, +0.02] nm^−1^ in all four regimes initiated from both flat and sinusoidal membrane patches (**Fig. S9a–c**).

**FIG. 4.**
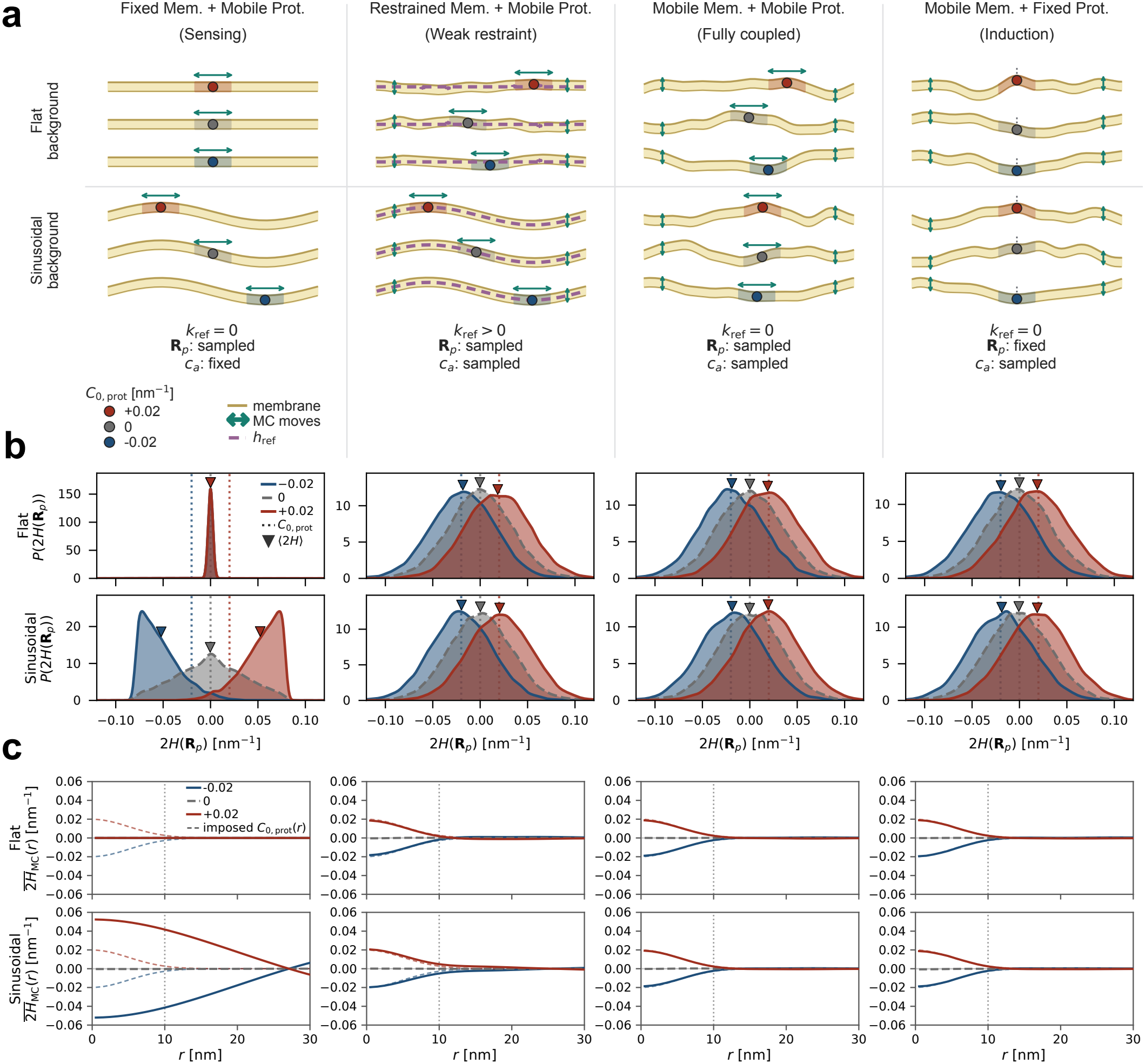
Curvature sensing and induction can be disentangled under controlled protein–membrane sampling regimes. **(a)** Schematic of sensing (fixed membrane, mobile protein), weak restraint (restrained membrane, mobile protein), fully coupled sampling (mobile membrane and protein), and induction (mobile membrane, fixed protein). Arrows indicate the sampled degrees of freedom, **R**_*p*_ and/or *c*_*a*_, and *h*_ref_ denotes the reference height field (red dotted curve). Blue, gray, and brick red represent separate single-protein simulations with *C*_0,prot_ = −0.02, 0, and +0.02 nm^−1^, respectively, with *a*_*p*_ = 2 nm and *σ*_*p*_ = 5 nm. **(b)** Probability densities of the local curvature at the protein position, *P*(2*H*(**R**_*p*_)). Filled curves show kernel-density estimates pooled across three independent replicates. Vertical dotted lines mark the peak amplitudes *C*_0,prot_ of the imposed Gaussian spontaneous-curvature fields, and downward triangles indicate the mean sampled curvature, ⟨2*H*(**R**_*p*_)⟩ at the protein center. **(c)** Protein-centered annular curvature profiles, 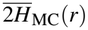, versus projected radial distance *r*. Individual curves show replicate-averaged profiles; shaded bands indicate ± SEM across three independent replicates. Colored dashed curves show the annular averages of the marked imposed Gaussian spontaneous-curvature fields, and the vertical dotted lines mark *r* = 2*σ*_*p*_ = 10 nm. For all panels, flat and sinusoidal backgrounds test the role of pre-existing curvature while maintaining the same target excess area for mobile membranes. Frozen sensing controls retain their original geometric areas.

The protein-site curvature distributions, *P*(2*H*(**R**_*p*_)), reveal distinct responses to membrane or protein mobility (**Fig. 4b**). On the frozen flat membrane, all three protein types sample zero curvature, as expected. On the frozen sinusoidal membrane, proteins with nonzero *C*_0,prot_ preferentially occupy regions whose curvature has the same sign as the imposed field, whereas the *C*_0,prot_ = 0 control samples the background curvature distribution without sign preference. Because the landscape cannot deform, the sampled ⟨2*H*(**R**_*p*_) ⟩ ≃ ±0.052 nm^−1^ reflects this redistribution over available curvature patches, rather than membrane relaxation toward *C*_0,prot_ = ±0.02 nm^−1^. By contrast, for the nonzero-curvature proteins, the three mobile-membrane protocols yield broader, substantially overlapping distributions with signed means close to ± 0.019 nm^−1^, whereas the neutral control remains centered near zero.

Protein-centered annular profiles, 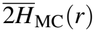, distinguish this local membrane response from sampling of pre-existing curvature (**Fig. 4c**). For nonzero *C*_0,prot_, mobile membranes develop sign-matched curvature near the protein that decays toward the far-field values beyond its footprint. Fully coupled and fixed-protein induction profiles are closely comparable across the two backgrounds, while weak restraint retains some background dependence. The broad profiles in frozen sinusoidal sensing instead reflect preferential occupation of an unchanged curvature landscape, not protein-induced deformation. Thus, a biased protein-site curvature distribution alone does not distinguish sensing from induction.

To determine whether protein-site curvatures sampled in MC runs are enriched beyond their availability across the membrane, we compared the protein-sampled and membrane-wide curvature distributions using the apparent enrichment free energy (Eq 20; **Fig. S9d**). Negative values indicate preferential association with a curvature range rather than simply its prevalence in the membrane. Integrated sign-aligned enrichment is approximately −1.15 *k*_B_*T* on the frozen sinusoidal landscape, compared with approximately −0.56 to −0.62 *k*_B_*T* across all three mobile-membrane protocols. Together, these controls identify sensing and induction as reciprocal limits of the same curvature-coupling energy: protein moves select favorable curvature environments, whereas membrane moves reshape those environments around the protein.

### E. Membrane-mediated protein interactions

Next, we asked whether two proteins that impose preferred membrane curvature can interact through the membrane. To define how the two curvature fields interact, we implemented a saturating-occupancy curvature model (Eq. 18 with *C*_0,mem_ = 0, *σ*_*p*_ = 7 nm, and *a*_*p*_ = 2 nm). This overlap and saturation behavior is illustrated schematically (**Fig. 5a**).

**FIG. 5.**
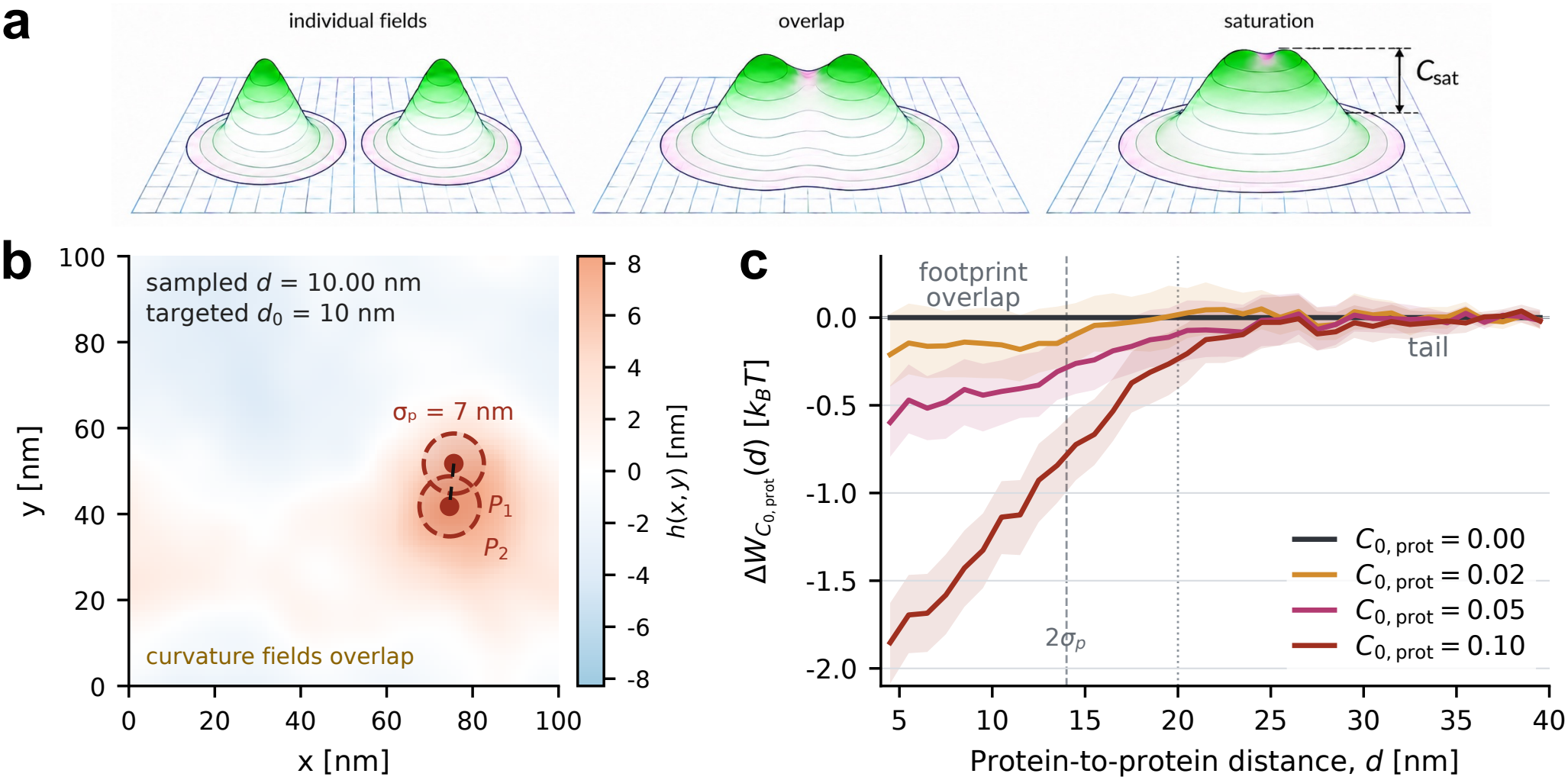
Membrane-mediated pair interactions. (**a**) Schematic of the saturating-occupancy curvature-field model. Individual protein curvature fields combine in the overlap region but saturate at the maximum preferred curvature *C*_sat_, preventing unbounded addition of overlapping fields. (**b**) Representative membrane-height field *h*(*x, y*) for two curvature-inducing proteins in a 100 × 100 nm^2^ periodic membrane patch. Umbrella-sampling simulations were performed over protein separations *d* = 4–40 nm. The representative configuration shows the *d*_0_ = 10 nm window, where the sampled center-to-center separation is *d* = 10.0 nm. Dashed circles indicate the curvature-footprint width *σ*_*p*_ = 7 nm; the solid protein cores have radius *a*_*p*_ = 2 nm. (**c**) Difference potentials of mean force, 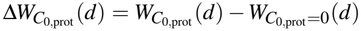, obtained from WHAM analysis of umbrella-sampling simulations using the saturating-occupancy curvature model. Curves show *C*_0,prot_ = 0.00, 0.02, 0.05, and 0.10 nm^−1^, with *σ*_*p*_ = 7 nm and *a*_*p*_ = 2 nm. Shaded regions denote 95% paired moving-block-bootstrap intervals from three independent replicates. The dashed vertical line marks *d* = 2*σ*_*p*_ = 14 nm, the nominal footprint-overlap scale. Negative Δ*W* denotes a favorable interaction relative to the *C*_0,prot_ = 0 control.

To test this, we performed umbrella-sampling simulations over protein separations *d* = 4–40 nm. **Fig. 5b** shows a representative configuration from this umbrella-sampling window, where the sampled center-to-center separation is *d* = 10.0 nm.

The raw distance distribution *P*_sim_(*d*) increases with separation because the number of relative 2D configurations grows with distance. We therefore generated the geometric reference distribution *P*_0_(*d*) by uniformly sampling relative positions in the periodic box, subject to *d* ≥*d*_min_ = 2*a*_*p*_. For *d* < *L*/2, *P*_0_(*d*) ∝ 2*πd*/*L*^2^ (**Fig. S10a**). We reconstructed the unbiased distance distribution with WHAM and divided by *P*_0_(*d*) before calculating the membrane-mediated PMF (**Fig. S10b**).

The curvature-induced difference PMF was then obtained as 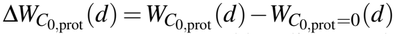, thereby removing the common geometric and baseline membrane contributions.

We find that the interaction becomes progressively more favorable as the imposed curvature increases. For *C*_0,prot_ = 0.02 nm^−1^, the attraction is weak, with a minimum of approximately −0.2 *k*_B_*T* at the smallest sampled separations. Increasing the curvature to *C*_0,prot_ = 0.05 nm^−1^ produces a deeper minimum of approximately −0.6 *k*_B_*T*, whereas *C*_0,prot_ = 0.10 nm^−1^ produces the strongest attraction, reaching approximately −1.8 *k*_B_*T* at short separation. At the nominal footprint-overlap distance *d* = 2*σ*_*p*_≃ 14 nm, the corresponding differences are approximately −0.1, −0.3, and −0.7 *k*_B_*T* for *C*_0,prot_ = 0.02, 0.05, and 0.10 nm^−1^, respectively. All curves approach the control value at large separation, with only weak residual differences beyond approximately 20– 30 nm.

### F. Protein curvature coupling and collective remodeling

We next examined collective membrane remodeling. We varied the protein area fraction *φ*_*p*_ = 3%, 5%, 10% and spontaneous curvature *C*_0,prot_ = +0.02, +0.05, +0.10 nm^−1^. Using the saturating-occupancy model (Eqs. 17–18), we performed fully coupled membrane–protein simulations for nine conditions, and a protein-free reference (**Table S2**). Representative late-time configurations show how protein spontaneous curvature and coverage jointly shape the membrane (**Fig. 6a**).

**FIG. 6.**
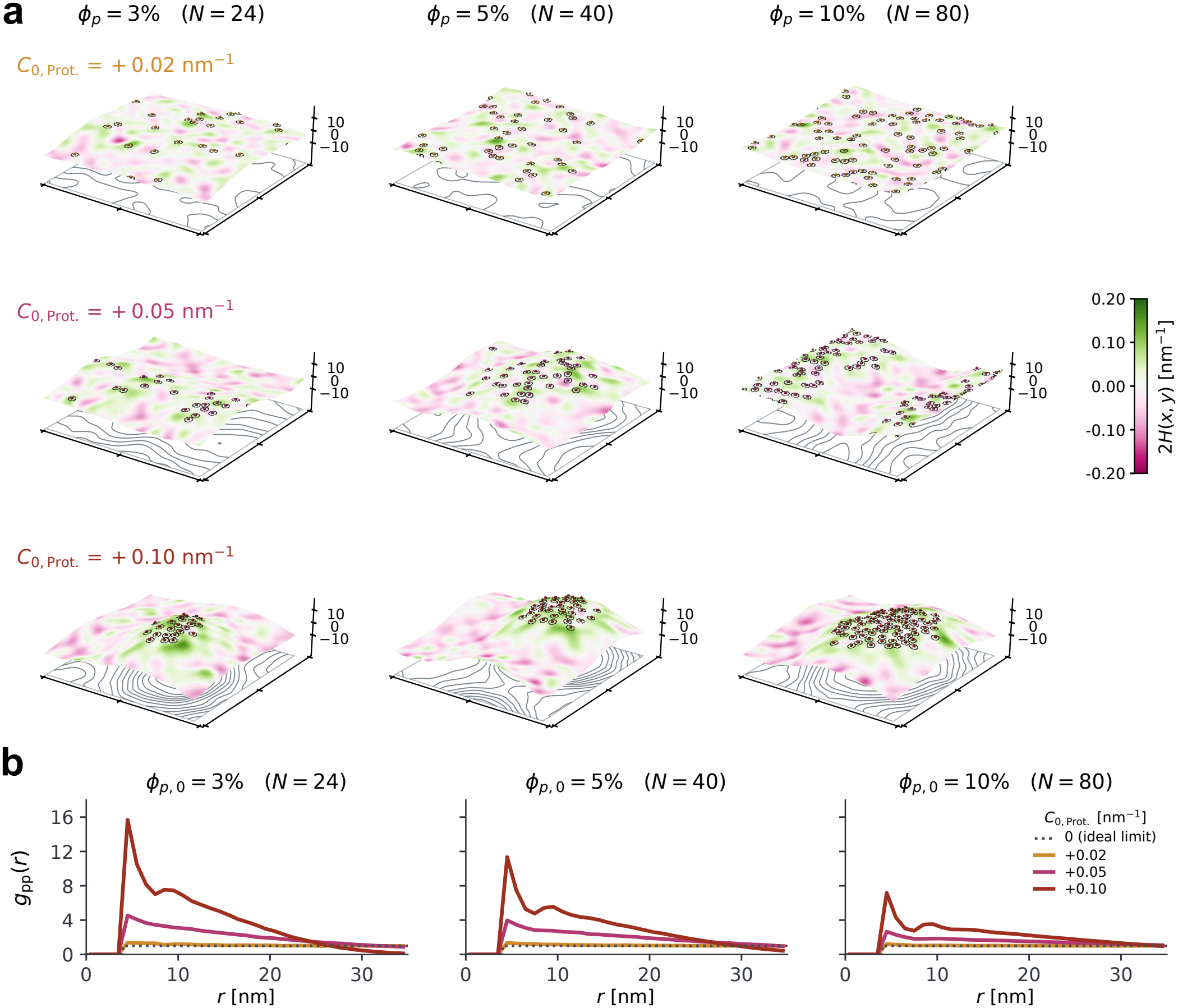
Collective membrane remodeling and curvature-dependent protein organization. (**a**) Representative equilibrated membrane configurations at protein area fractions *φ*_*p*_ = 3%, 5%, 10%, corresponding to *N*_*p*_ = 24, 40, 80 proteins (columns). Rows show increasing protein spontaneous curvature, *C*_0,prot_ = +0.02, +0.05, +0.10 nm^−1^. The height fields are colored by local mean curvature, 2*H*(*x, y*), using the shared color scale; protein positions are marked by colored spheres and circles (*σ*_*p*_ = 7 nm), and the contours show height levels projected onto the *xy* plane. (**b**) Protein–protein radial distribution function, *g*_*pp*_(*r*), at the three protein area fractions. The radial distribution is normalized to the ideal 2D reference 2*πrρ*_prot_, with *ρ*_prot_ = *N*_prot_/*A*_*p*_, using minimum-image distances and the plotted range *r* < *L*/2. Solid curves correspond to the three values of *C*_0,prot_; the dotted gray curve shows the zero-spontaneous-curvature protein limit.

At each sampled surface coverage, the *C*_0,prot_ = +0.02 nm^−1^ surfaces exhibit relatively shallow, spatially distributed curvature fluctuations. At +0.05 nm^−1^, broader, more coherent curvature domains become apparent. Increasing *C*_0,prot_ to +0.10 nm^−1^ produces pronounced dome-like large-scale membrane deformations, with proteins concentrated over regions of positive mean curvature and neighboring regions of negative curvature. This progression is visible at all three coverages, *φ*_*p*_ = 3%, 5%, 10% (*N*_*p*_ = 24, 40, 80); increasing coverage adds proteins and populates the remodeled regions, while increasing *C*_0,prot_ most clearly strengthens the curvature pattern.

We next quantified the spatial organization of proteins using the radial distribution function. The protein–protein radial distribution functions show a first-neighbor peak near *r*≃ 4.5 nm whose height rises from approximately 1.2–1.4 at *C*_0,prot_ = +0.02 nm^−1^ to 2.7–4.5 at +0.05 nm^−1^ and 7.2–15.7 at +0.10 nm^−1^ (**Fig. 6b**). At fixed curvature, the peak height decreases as surface coverage increases. The first-peak height is approximately the local contact density divided by the mean protein density. In the clustered state, the local density is limited by excluded volume, so the peak can decrease roughly as 1/*φ*_*p*_. It therefore does not by itself indicate a weaker association; the coordination number and largest-cluster fraction provide the corresponding measures of association. In contrast, the integrated projected coordination number, 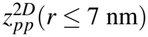 increases with protein density, showing that the absolute number of neighbors within this radius rises (**Fig. S11a**). Further, analysis of protein clusters reveals how the organization changes with coverage. We find that the mean fraction of proteins in the largest cluster is approximately 0.09–0.11 for *C*_0,prot_ = +0.02 nm^−1^, 0.26–0.36 for +0.05 nm^−1^, and 0.92–0.99 for +0.10 nm^−1^ (**Fig. S11b**). The cluster fraction grows with coverage at the two higher curvatures, and at +0.10 nm^−1^ nearly the entire protein population belongs to one large connected cluster. By contrast, proteins with small curvatures remain weakly clustered across the density range. At low *C*_0,prot_, the measured excess area, ⟨*A* −*A*_*p*_⟩, is relatively small and *L*_*x*_ remains near its initial value; at high *C*_0,prot_, excess area is larger and *L*_*x*_ contracts, consistent with stronger curvature-driven remodeling (**Fig. S11c**,**d**). Furthermore, the height spectrum shows stronger low-*q* fluctuations at higher *C*_0,prot_, with a clearer dependence on curvature as opposed to protein coverage (**Fig. S11e**).

Overall, increasing protein curvature is associated with stronger protein clustering, greater excess area, frame contraction, and enhanced long-wavelength membrane fluctuations. Protein coverage, however, has a clearer effect on cluster connectivity. Together, these simulations support collective membrane remodeling and curvature-associated protein organization, consistent with reciprocal curvature coupling in which protein enrichment and shared membrane deformations promote spatial organization.

## V. DISCUSSION

This work contributes an integrated and validated Fourier-space MC framework for periodic Monge-gauge membrane patches. Rather than sampling grid-point heights or triangulated vertices directly, the method samples collective real Fourier modes that automatically satisfy PBCs and connect directly to the Helfrich fluctuation theory^26–28^. Within the finite-dimensional state space defined by the retained Fourier basis and numerical grid, the current implementation evaluates the full non-linear Monge-gauge metric, area element, curvature fields, and Helfrich energy without invoking approximations in the production Hamiltonian. Symmetric proposals and the Metropolis criterion therefore target the implemented Boltzmann distribution, subject to equilibration, finite-cutoff, and numerical quadrature limits.

This representation gives the sampler a dual role as both a simulation engine and a framework for mode-resolved diagnostics. Fourier coefficients, *q*-shell powers, fluctuation spectra, bending rigidity, area storage, and frame-tension effects can be analyzed using the same variables used for sampling.

Mode-dependent proposal widths *s*_*c*_(*q*) are tuned during burn-in and held fixed during production, improving the sampling of slow long-wavelength modes^38^. When enabled, the nonlinear area and curvature terms, together with the membrane and protein measure corrections, are evaluated consistently within the same acceptance energy^13^. This approach is therefore especially well-suited for controlled and transparent sampling of nonlinear periodic Monge-gauge membranes. It also avoids mesh-connectivity updates, irregular-curvature stencils^49^, and molecular details that are outside the intended continuum model^50,51^.

The present model prioritizes transparent Fourier-mode control and direct comparison to continuum theory over molecular resolution and explicit lipid-protein chemistry. Despite this reduced continuum description, the model inherits the Monge gauge restrictions. For instance, it cannot represent re-entrant surfaces, overhangs, or closed vesicles, which the single-valued height representation excludes^3,6^. Fixed model parameters cannot easily capture dynamic molecular processes such as lipid packing, molecular diffusion, explicit solvent effects, and topological changes^52^. The Fourier cut-off removes short-wavelength structure, while the finite periodic box fixes the longest accessible wavelength. These limitations complement triangulated-surface approaches^43^ such as FreeDTS^53^ and TriMem^44^, which can sample vertex positions and mesh connectivity for large triangulated surfaces and strongly curved closed membrane morphologies^54^.

A central advantage of the present approach is that the MC sampler retains the nonlinear Monge-gauge geometry while sampling directly in Fourier space. The surface metric, area element, and mean curvature are evaluated using the full expressions *g* = 1 + |∇*h*|^2^, 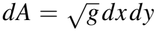, and the nonlinear Monge form of 2*H*[*h*], rather than their small-slope approximations. Consequently, we evaluate the Helfrich bending energy and excess-area control using the real membrane area and nonlinear curvature at every MC step, while enforcing periodicity exactly via the Fourier basis and computing derivatives analytically from the retained modes. Localized protein curvature fields enter as spatial shifts in 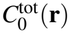 inside this same nonlinear Helfrich functional. Thus, the method is an exact nonlinear Monge-gauge Fourier MC sampler within the specified Fourier truncation and real-space quadrature grid, with optional metric-measure corrections used to make the sampled coordinate measure more geometrically consistent.

The validation results show that the implementation behaves as expected in analytically controlled limits. In the flat *C*_0_ = 0 membrane, the sampled mode spectrum follows the Helfrich prediction, and inverse-spectrum analysis recovers the imposed bending rigidity and internal-area multiplier. The temperature-ladder and density-of-states tests further support Boltzmann-consistent sampling across a broader energy range. When excess area is imposed under PBC, the membrane stores area primarily through long-wavelength undulations, producing correlated changes in roughness, bending energy, and shell power. Under a fixed projected periodic frame, uniform bulk spontaneous curvature does not simply generate a uniform mean curvature. Instead, topology and boundary conditions frustrate the response, which appears primarily as energetic penalties and modest redistribution of low-*q* power. Thermal fluctuations convert geometric constraints (fixed projected frame) into effective elastic responses: at fixed real area, height modes compete for the available excess area, producing constraint-induced mode coupling and an apparent fluctuation tension in the measured spectrum^7,8,11–13^. This distinction is important because spontaneous curvature in a periodic Monge patch is not equivalent to spontaneous curvature in a closed vesicle or a membrane with free boundaries.

The initial-shape relaxation tests emphasize that membrane-shape convergence must be interpreted in terms of the relevant observables. Under a common Hamiltonian, distinct starting surfaces converge in roughness and Fourier-shell power. Yet, finite trajectories can retain real-space memory through the phase and orientation of the slowest low-*q* modes^26^. For a single localized isotropic curvature field, the response is quantified through the annular membrane-curvature profile and its spatial attenuation. The protein simulations separate curvature sensing from curvature induction by fixing or releasing the membrane and protein degrees of freedom^20,48^. A mobile protein on a fixed membrane measures curvature sensing; a fixed protein on a mobile membrane isolates induction; and the fully coupled case combines both^16,21^. The observed sign-selective sampling of 2*H*(*R*_*p*_) supports curvature sensing, while the fixed-protein simulations demonstrate induction through membrane remodeling. Two-protein simulations extend this analysis to membrane-mediated potentials of mean force^32^. At higher protein coverage^46^, remodeling becomes collective^42,55^, but per-protein curvature matching weakens because elastic coupling, finite excess area, excluded volume, and steric crowding frustrate ideal local curvature matching. We found that the saturating-occupancy curvature-field interaction model produces density-dependent protein sorting and collective remodeling. We studied collective remodeling using the protein–protein radial distribution function, the projected coordination number, the largest-cluster fraction, the excess area, the isotropic box-length change, and the low-*q* height spectrum. Together, these observables show that increasing the magnitude of spontaneous curvature promotes protein clustering, consistent with excess-area storage, projected-box contraction, and enhanced low-*q* membrane fluctuations. At higher protein coverage, the saturating-occupancy model produces connected clusters and promotes collective remodeling while reducing the per-protein curvature match^39^.

Several extensions would make the framework more broadly useful. For instance, extensions could implement additional bounded curvature-field interaction rules, treatment of explicit anisotropic curvature fields with sampled rotational degrees of freedom, and sample spatially varying Gaussian fields whose positions, widths, amplitudes, and preferred conformations are variable^45^. Hybrid Fourier–real-space representations could combine efficient long-wavelength sampling with local descriptions of short-wavelength protein footprints. Direct comparisons with triangulated-surface and particle-based membrane models would help define the range over which the Fourier Monge-gauge sampler is quantitatively accurate^25,43,44^. This work shows that a continuum membrane theory can be turned into a practical mesoscale simulation tool, linking analytically controlled curvature physics to biologically relevant protein-driven membrane remodeling.

## DATA AND CODE AVAILABILITY

The data that support the findings of this study are available from the corresponding author upon reasonable request. The custom Python source code, example input files, and a minimal test case for running the Fourier MC membrane simulation workflow are available at https://gitlab.com/ccblab/fourier-space-monte-carlo-simulations.

## SUPPLEMENTARY MATERIAL

See the Supplementary Material for additional methodological details, diagnostic analyses, Figures S1–S11, Supplementary Texts S1–S4, and the complete simulation inventories in Tables S1 and S2.

## AUTHOR DECLARATIONS

## Conflict of Interest

The authors have no conflicts to disclose.

## Author Contributions

[Ramachandra M. Bhaskara]: Conceptualization, Methodology, Software, Validation, Formal analysis, Investigation, Data curation, Visualization, Writing–original draft, Writing– review and editing, revision, Funding acquisition.

[Jürgen Köfinger]: Conceptualization, Formal analysis, Data curation, Writing – review and editing, revision.

## ACKNOWLEDGMENTS

We thank Prof. Gerhard Hummer for his mentorship, scientific inspiration, and continued encouragement. The initial ideas that seeded this project were developed during R.M.B.’s postdoctoral work in his group, where discussions on membrane mechanics, statistical sampling, and coarse-grained descriptions of biomolecular systems shaped the direction of this work. R.M.B. acknowledges support from the Johanna Quandt Foundation and the Frankfurt Institute for Advanced Studies (FIAS). J.K. acknowledges support from the Max Planck Society. We acknowledge the Goethe NHR cluster at the Center for Scientific Computing, Goethe University Frankfurt, for providing computational resources. This work is funded by the Deutsche Forschungsgemeinschaft (DFG, German Research Foundation) under Germany’s Excellence Strategy — EXC-3094 — 533751785. We also thank Plamen Kondev, Izabela Dwojak, Kateryna Lohachova, Balázs Fábián, and Sanjoy Paul for their critical reading and comments on the manuscript. We are pleased to contribute this work to the Festschrift honoring Gerhard Hummer’s broad and lasting impact on molecular biophysics.

## Appendix A: Fourier representation and mode truncation

Imposing PBCs discretizes the allowed in-plane wave vectors as

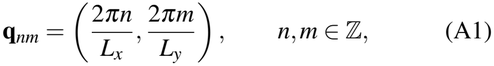

where *n* and *m* are dimensionless integer Fourier-mode indices along the *x*- and *y*-directions, respectively. Since the height field is real, its complex Fourier coefficients satisfy Hermitian symmetry, so the coefficients at *q* and −*q* are complex conjugates and not independent. We therefore use the equivalent real sine–cosine basis rather than independent complex coefficients, with corresponding wavenumbers *q*_*x,n*_ = 2*πn*/*L*_*x*_ and *q*_*y,m*_ = 2*πm*/*L*_*y*_, to define the height field,

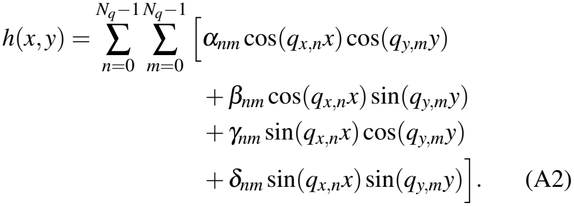

Here *α*_*nm*_, *β*_*nm*_, *γ*_*nm*_, and *δ*_*nm*_ are real Fourier coefficients multiplying the cosine–cosine, cosine–sine, sine–cosine, and sine–sine basis functions, respectively. By default, the constant height mode *α*_00_ is fixed to zero (see Sec. C), which fixes the arbitrary vertical origin of the Monge surface without changing the physics of membrane shapes. Further, the basis functions that contain sin(0) are inactive and not sampled.

The retained active coefficients can be written compactly as

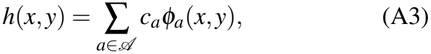

where *a* labels an active real-basis coefficient, *c*_*a*_ is its amplitude, and *φ*_*a*_ is the corresponding dimensionless basis function. Here *A* consists of the triples (basis family, *n, m*) for which the corresponding basis function is nonzero, excluding *α*_00_, and *a* labels these active coefficients. For *n, m* > 0, the four real sine–cosine products correspond to the four wave vectors (±*n*, ±*m*). The number of active Fourier coefficients is given by

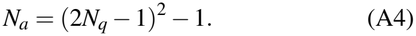

They form an orthogonal basis over the projected membrane area, and each basis function is an eigenfunction of the 2D Laplacian.

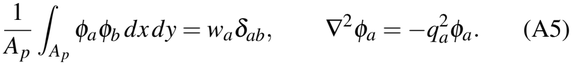

Here *δ*_*ab*_ is the Kronecker delta, and 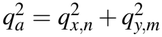 for the mode indexed by (*n, m*), and *w*_*a*_ is the spatial mean of 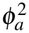 that depends on whether the mode oscillates in one or both directions. For active non-constant modes, *w*_*a*_ = 1/2 when the basis oscillates in one direction and *w*_*a*_ = 1/4 when it oscillates in both directions. We use these weights when comparing real-coefficient powers with continuum fluctuation theory.

In the truncated real-basis implementation, we store only the non-negative index pairs 0 ≤*n, m* < *N*_*q*_ explicitly, while the corresponding negative-index partners are implied by the real-valued constraint on *h*(*x, y*). The cutoff removes shorter-wavelength modes beyond the retained Fourier representation.

Surface fields, curvature fields, and energies are evaluated on a finite periodic projected grid,

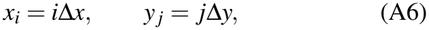

where *i* = 0, …, *N*_*x*_ −1, *j* = 0, …, *N*_*y*_ −1, *N*_*x*_ = *L*_*x*_/Δ*x*, and *N*_*y*_ = *L*_*y*_/Δ*y*. The retained Fourier modes are chosen below the grid-resolvable Nyquist cutoff to avoid aliasing,

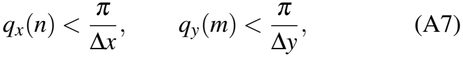

consistent with the sampling theorem and standard spectral-method practice^47,56–58^. Derivatives of *h*(*x, y*) are then evaluated analytically from the retained Fourier basis, so no finite-difference stencil is required for the curvature calculation.

## Appendix B: Monge-gauge geometry and sampling measure

The Monge map represents a surface as the graph of a height function, **r**(*x, y*) = (*x, y, h*(*x, y*)), making the metric, area element, and curvature fields explicit functions of *h* and its derivatives. It is therefore a convenient formulation for planar or weakly deformed membrane patches, while excluding overhangs and topology changes^3,6,34,49^. The surface metric induced by Eq. 1 has determinant

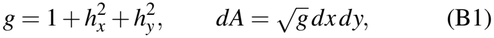

where subscripts denote partial derivatives. The true membrane area is therefore

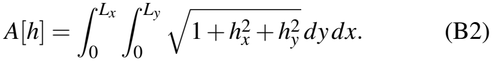

The mean-curvature convention used by the current implementation is

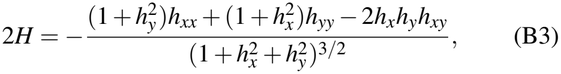

and the Gaussian curvature is

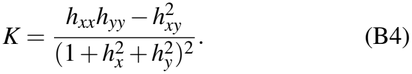

The principal curvatures are obtained from

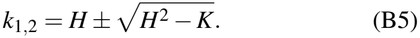

In the small-slope limit, |∇*h*| ≪ 1, the geometry reduces to

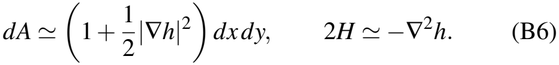

With this convention, positive-height caps have positive mean curvature, and we use the same sign convention when assigning bulk or protein spontaneous curvature.

The same Monge metric also determines the optional metric-measure corrections used in MC ensembles^5,25^. For a fixed grid, box size, and retained Fourier basis, the transformation between active Fourier coefficients and height values is linear, so its corresponding Jacobian is constant and does not affect Metropolis acceptance ratios. When you sample the membrane with a surface-normal measure rather than the projected height-coordinate measure, you can account for this difference with an optional membrane metric-measure correction. The upward unit normal is

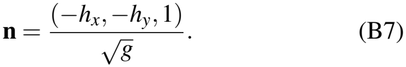

A vertical height displacement *δh* has a normal component

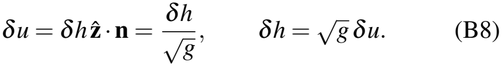

Thus, if the membrane measure is taken to be uniform in local normal displacement *δu* rather than vertical height displacement *δh*, then at grid point *l*,

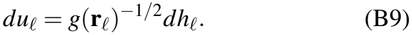

Relative to the projected height-coordinate measure, this gives the membrane-measure weight

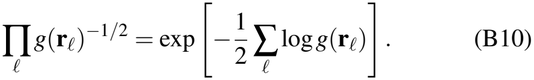

Writing this factor as part of the Boltzmann weight gives

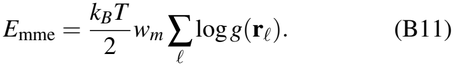

Here *w*_*m*_ is the finite-resolution quadrature weight used by the current MC implementation. In the default sampled-mode cutoff, *w*_*m*_ = *N*_active_/*N*_grid_ scales the grid sum by the ratio of active Fourier coefficients to real-space grid points; the optional grid-height measure uses *w*_*m*_ = 1. Therefore, this optional Monge-gauge sampling measure can be treated as a membrane metric-entropy correction (*E*_mme_).

For small slopes,

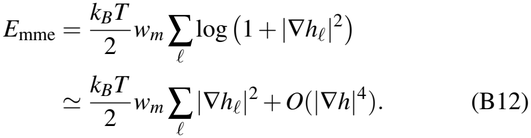

By relating the above discrete grid sum to a continuum integral using

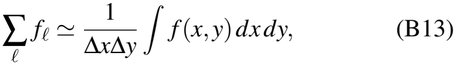

the leading term is equivalent to a tension-like contribution

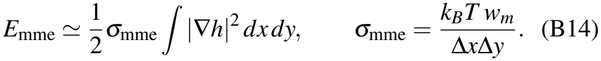

This is a metric-measure contribution and should not be confused with the frame tension *τ* or the internal area multiplier *σ* ^12,13^.

In MC runs with mobile proteins, the protein center translation moves are proposed in projected coordinates, *d*^2^*R*_*p*_ = *dx*_*p*_*dy*_*p*_. If the desired prior for mobile protein centers is uniform over real membrane area rather than projected area, then

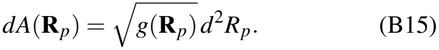

The real-area prior, relative to projected-coordinate sampling, contributes

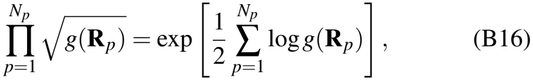

which corresponds to

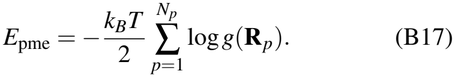

This optional prior real-area correction for mobile protein centers is the protein-metric entropy correction term *E*_pme_. For fixed protein patterns or projected-area priors, *E*_pme_ = 0. The terms *E*_mme_ and *E*_pme_ therefore modify the sampled probability measure, not the underlying Helfrich elastic energy.

## Appendix C: MC Sampling in Fourier coefficient space

We perform MC sampling in Fourier coefficient space using symmetric random-walk proposals and the Metropolis acceptance rule^59^, following the broader use of Fourier-space MC methods for fluctuating fields^13,33,35,36,41^. For mode-dependent optimized Fourier-MC proposal tuning, we use Tröster’s per-wave-vector acceptance-rate strategy^38^. The sampled state **X** consists of the active Fourier coefficients and, when proteins are enabled, the protein coordinates and type Labels{**R**_*p*_, *τ*_*p*_}. In homogeneous single-type runs, the type labels and associated protein parameters are fixed. The target distribution is given by

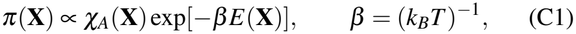

where *E* is the total energy defined above and *χ*_*A*_ is the area-window indicator function. For soft or unconstrained area control, *χ*_*A*_ = 1. For hard area control, membrane-shape trial states outside the allowed area window are rejected before the Metropolis test; protein-only moves do not change the membrane area and therefore bypass this hard-area filter. At each MC step, the sampler chooses among the enabled degrees of freedom. If proteins are enabled and mobile, a protein move is attempted with probability *p*_prot_; if membrane coefficients are frozen, mobile-protein moves are attempted whenever possible. Otherwise, when membrane coefficients are mobile, the sampler attempts to update them. Protein moves are Gaussian translations by default. The trial state **X**^′^ is accepted with

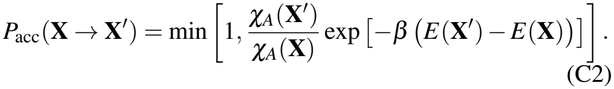

For allowed hard-area moves and for all soft-area simulations, *χ*_*A*_(**X**^′^) = *χ*_*A*_(**X**) = 1, reducing the rule to the usual Metropolis form.

The coefficient move set is defined on the set of active real Fourier coefficients, *A* (**Fig. 1d**). Within a run, the input configuration determines whether the membrane coefficient proposal type is single-coefficient, shell, or global move. The implementation stores a proposal width *s*_*a*_ for each active coefficient. In scalar-width runs, *s*_*a*_ = *s*_*c*_. In harmonic-width runs, the coefficient width is mode-dependent.

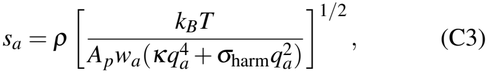

with configured lower and upper bounds. Here *ρ* is a dimensionless configured scale factor, while *σ*_harm_ is the small-slope tension-like coefficient used only to construct the initial proposal-width table; when the metric-measure correction is enabled, its small-slope contribution is included in *σ*_harm_. In tuned harmonic-width runs, the initial table defines base widths 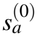, and coefficients in each constant-*q* shell are multiplied by a shell factor *m*(*q*_*s*_), so that

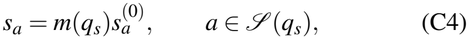

with the configured bounds applied to the base widths before multiplication by *m*(*q*_*s*_). During burn-in, the implementation accumulates the attempted and accepted moves for each proposed shell over a tuning window of *n*_tune_ MC steps. If shell *q*_*s*_ has at least *N*_min_ attempts in that window, its multiplier is updated by a Robbins–Monro-style log-width rule,

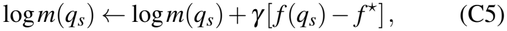

where *f a*(*q*_*s*_) is the measured acceptance fraction in shell *q*_*s*_, and *f* ^⋆^ is the target acceptance fraction, and *γ* is the tuning learning rate^38^. The updated multiplier is clipped to the configured range *m*_min_ ≤*m*(*q*_*s*_) ≤*m*_max_, the proposal-width table is rebuilt, and the window counters are reset. This adaptation is performed only during burn-in; at the end of burn-in, the final *m*(*q*_*s*_) values, and therefore the final *s*_*c*_(*q*_*s*_) table, are frozen and used unchanged for production sampling.

A single-coefficient move selects one active coefficient and proposes

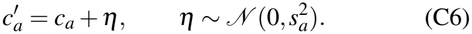

A global move perturbs all active coefficients at once:

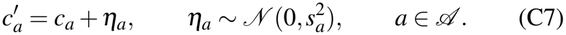

A shell move first selects a stored constant-*q* shell

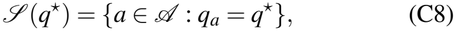

and then perturbs all coefficients in that shell:

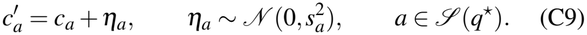

Single-coefficient moves provide robust local equilibration in Fourier space, whereas shell and global moves are optional, efficiency-enhancing proposals that accelerate the relaxation of collective wavelength-specific and whole-surface shape fluctuations while preserving the same Metropolis target distribution. For tuned runs, this statement applies to production after burn-in adaptation has been frozen. The coefficient-to-height map is linear for a fixed grid, box, and retained basis, so the coefficient-space Jacobian is constant and cancels from the Metropolis acceptance ratios.

For a protein-translation move, one mobile protein is selected uniformly and translated into the projected plane:

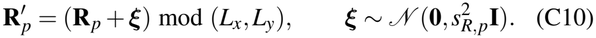

Here *s*_*R,p*_ is the translation proposal width for protein *p*. When hard protein exclusion is enabled, translations that violate the configured minimum center-to-center distance, or, when no global distance is set, the pairwise sum of footprint widths, are rejected before the Metropolis test. The present isotropic protein model has no orientational degree of freedom. The implemented production coefficient and protein proposals are symmetric, so no proposal-ratio correction is required.

For an isotropic box-area move, the log-acceptance ratio contains

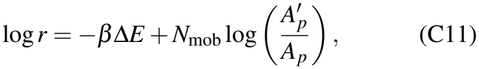

where *N*_mob_ is the number of mobile proteins and the second term is the projected-coordinate Jacobian. Thus, box moves include both the complete energy difference and the corresponding configurational measure correction.

**Appendix D: Numerical inputs and recorded observables**

Each simulation is controlled by a parameter file specifying the projected box, grid spacing, Fourier cutoff, elastic constants, area-control mode, optional frame-tension-controlled sampling, MC settings, trajectory output, and optional protein parameters. The principal membrane inputs are

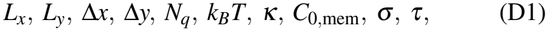

where *τ* is used when isotropic projected-area moves are enabled. Additional inputs specify the number of MC steps, burn-in, sampling interval, random seed, coefficient-move type, proposal-width mode, proposal widths, and, when enabled, the proposal-tuning parameters.

Area-control inputs specify the mode, target area *A*_0_ or target excess area, the hard-area tolerance, and the harmonic modulus *K*_*A*_. Frame-tension-controlled sampling additionally specifies the isotropic box move probability, projected-area proposal width, projected-area bounds, and optional burn-in tuning parameters.

Protein inputs specify the copy number *N*_*p*_, initial positions or an initialization rule, translation proposal width *s*_*R*_, protein-move probability *p*_prot_, whether protein positions are frozen or grid-snapped, optional excluded volume and minimum center distance, the protein curvature amplitude *C*_0,prot_, footprint width *σ*_*p*_, curvature-combination mode, saturation magnitude *C*_sat_, and the optional protein area-footprint radius. Distance restraint inputs specify the restraint force constant, target separation, and the two restrained protein indices. Shape-reference inputs specify whether the membrane is restrained to an initial or externally supplied height field, the reference source *h*_ref_, and the force constant *k*_ref_.

At the configured history-sampling interval, the code records the total energy and its active components,

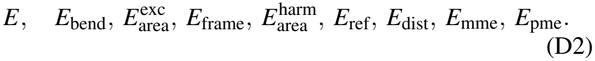

The sampled area and projected-box observables are

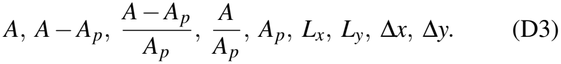

For simulations with two proteins, the current minimum-image separation and the distance-restraint energy are also recorded. The code records height and curvature statistics,

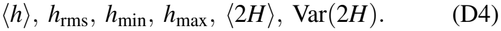

The trajectory stores the scalar mean curvature *H*(*x*_*i*_, *y* _*j*_); quantities reported in the analysis are expressed as 2*H*. For shape-restraint simulations, the reference energy and height mismatch are recorded as

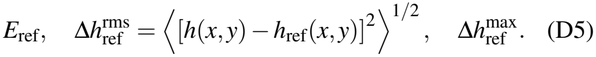

The dominant Fourier mode is tracked through its mode indices, wave number, wavelength, and weighted power. When trajectory output is enabled, the periodic-grid trajectory stores

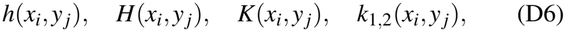

together with the Fourier coefficients, protein positions, pair distance, projected area, and the instantaneous box dimensions. The final-state coefficient archive additionally stores

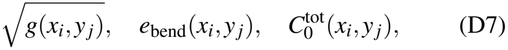

and, when applicable, the reference height and reference deviation. The metric determinant and its logarithm are reconstructed from the stored area density through 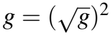 and log 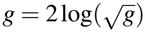.

The sampled Fourier coefficients are stored separately, so each saved shape can be reconstructed either from the height matrix or from the coefficient set. Protein positions are stored for each trajectory frame, while the protein curvature parameters and curvature-combination mode are recorded in the resolved input and run metadata. The output also includes per-coefficient Fourier-mode metadata, final proposal widths *s*_*c*_(*q*), shell proposal diagnostics, the burn-in *s*_*c*_(*q*)-tuning history, and the projected-area-move tuning history when these options are enabled.

## Appendix E: Spectral analysis and Fourier-mode observables

Spectral analysis was performed directly from the sampled real Fourier coefficients rather than from a discrete Fourier transform of the height grid^9,50,51,60^. For each active real basis coefficient *c*_*a*_(*t*), the associated wave number is

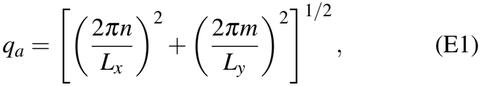

where *a* denotes one of the active real sine–cosine basis functions at reciprocal-index pair (*n, m*). The basis normalization factor *w*_*a*_ accounts for whether the real basis function is oscillatory in one or both projected directions. For the retained sine–cosine product basis, *w*_*a*_ = 1/2 for modes that are oscillatory in only one direction, and *w*_*a*_ = 1/4 for modes that are oscillatory in both directions. The weighted height-spectrum estimator was computed as

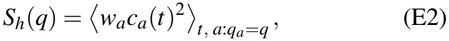

where the brackets denote averaging over equilibrated samples and over all active coefficients with the same *q*_*a*_. When several modes have the same wavenumber magnitude, their weighted powers are averaged within that degenerate *q*-shell. For integer-shell diagnostics, modes are also grouped by

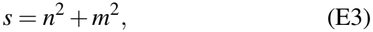

and the shell power is defined as

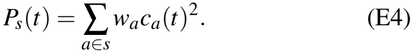

In the small-slope harmonic limit, the Fourier modes are independent, and the expected spectrum is reduced to^2,3,5^

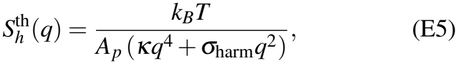

where *A*_*p*_ = *L*_*x*_*L*_*y*_, *κ* is the bending rigidity, and *σ*_harm_ = *σ* + *σ*_mme_ is the small-slope tension-like coefficient used for harmonic theory and proposal-width diagnostics. When the metric-measure correction is disabled, *σ*_mme_ = 0. For the strictly harmonic tensionless reference, *σ*_harm_ = 0, this reduces to *S*_*h*_(*q*) ∝ *q*^−4^. If *E*_mme_ is enabled, a run with internal area multiplier *σ* = 0 still has *σ*_harm_ = *σ*_mme_ in the small-slope diagnostic spectrum. The corresponding mode-resolved estimate of the bending rigidity is

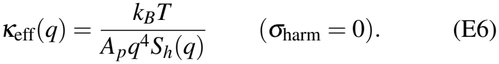

For a nonzero *σ*_harm_, the estimator is generalized to

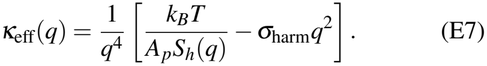

Deviations of *S*_*h*_(*q*) or *κ*_eff_(*q*) from these predictions were used as diagnostics for finite sampling, finite cutoff, area constraints, metric-measure corrections, or nonlinear shape effects.

## Appendix F: Initial shape definitions

The flat, sinusoidal, and saddle-shaped surfaces are defined analytically

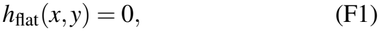

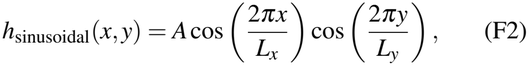

and

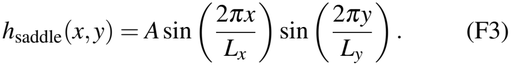

For the periodic Gaussian surface, a Gaussian bump is centered at (*x*_0_, *y*_0_) = (*L*_*x*_/2, *L*_*y*_/2). Periodicity is imposed by summing over periodic images of the Gaussian center,

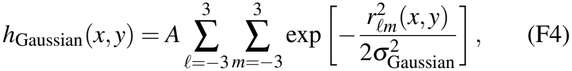

Where

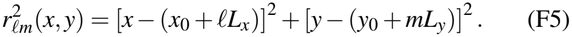

Here *A* is the Gaussian amplitude with width *σ*_Gaussian_. The finite image sum is a numerical approximation to the periodic Gaussian and is sufficient when *σ*_Gaussian_ ≪ *L*_*x*_, *L*_*y*_.

The Gaussian ridge, extended along *x* and localized in *y* is defined using the periodic minimum-image distance

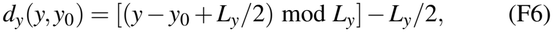

with *y*_0_ = *L*_*y*_/2, and

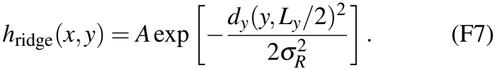

## Notes

### Competing Interest Statement

The authors have declared no competing interest.

## REFERENCES

1 P. B. Canham, “The minimum energy of bending as a possible explanation of the biconcave shape of the human red blood cell,” Journal of Theoretical Biology 26, 61–81 (1970).

2 W. Helfrich, “Elastic properties of lipid bilayers: Theory and possible experiments,” Zeitschrift fur Naturforschung C 28, 693–703 (1973).

3 U. Seifert, “Configurations of fluid membranes and vesicles,” Advances in Physics 46, 13–137 (1997).

4 R. Lipowsky, “The conformation of membranes,” Nature 349, 475–481 (1991).

5 S. A. Safran, Statistical Thermodynamics of Surfaces, Interfaces, and Membranes (Addison-Wesley, Reading, MA, 1994).

6 M. Deserno, “Fluid lipid membranes: From differential geometry to curvature stresses,” Chemistry and Physics of Lipids 185, 11–45 (2015).

7 L. Peliti and S. Leibler, “Effects of thermal fluctuations on systems with small surface tension,” Physical Review Letters 54, 1690–1693 (1985).

8 S. T. Milner and S. A. Safran, “Dynamical fluctuations of droplet microemulsions and vesicles,” Physical Review A 36, 4371–4379 (1987).

9 F. Schmid, “Fluctuations in lipid bilayers: Are they understood?” (2013), arXiv:1309.0097 [physics.bio-ph].

10 A. Guckenberger and S. Gekle, “Theory and algorithms to compute helfrich bending forces: A review,” Journal of Physics: Condensed Matter 29, 203001 (2017).

11 J.-B. Fournier, A. Ajdari, and L. Peliti, “Effective-area elasticity and tension of micromanipulated membranes,” Physical Review Letters 86, 4970–4973 (2001).

12 J.-B. Fournier and C. Barbetta, “Direct calculation from the stress tensor of the lateral surface tension of fluctuating fluid membranes,” Physical Review Letters 100, 078103 (2008).

13 H. Shiba, H. Noguchi, and J.-B. Fournier, “Monte carlo study of the frame, fluctuation and internal tensions of fluctuating membranes with fixed area,” Soft Matter 12, 2373–2380 (2016).

14 H. T. McMahon and J. L. Gallop, “Membrane curvature and mechanisms of dynamic cell membrane remodelling,” Nature 438, 590–596 (2005).

15 J. Zimmerberg and M. M. Kozlov, “How proteins produce cellular membrane curvature,” Nature Reviews Molecular Cell Biology 7, 9–19 (2006).

16 R. M. Bhaskara, P. Grumati, J. Garcia-Pardo, S. Kalayil, A. Covarrubias-Pinto, W. Chen, M. Kudryashev, I. Dikic, and G. Hummer, “Curvature induction and membrane remodeling by fam134b reticulon homology domain assist selective er-phagy,” Nature Communications 10, 2370 (2019).

17 S. A. Poveda-Cuevas, K. Lohachova, B. Markusic, I. Dikic, G. Hummer, and R. M. Bhaskara, “Intrinsically disordered region amplifies membrane remodeling to augment selective er-phagy,” Proceedings of the National Academy of Sciences of the United States of America 121, e2408071121 (2024).

18 J. C. Stachowiak, C. C. Hayden, and D. Y. Sasaki, “Steric confinement of proteins on lipid membranes can drive curvature and tubulation,” Proceedings of the National Academy of Sciences of the United States of America 107, 7781–7786 (2010).

19 T. Baumgart, B. R. Capraro, C. Zhu, and S. L. Das, “Thermodynamics and mechanics of membrane curvature generation and sensing by proteins and lipids,” Annual Review of Physical Chemistry 62, 483–506 (2011).

20 H. Noguchi, “Curvature-sensing and generation by membrane proteins: A review,” Soft Matter 21, 3922–3940 (2025).

21 B. J. Peter, H. M. Kent, I. G. Mills, Y. Vallis, P. J. G. Butler, P. R. Evans, and H. T. McMahon, “Bar domains as sensors of membrane curvature: The amphiphysin bar structure,” Science 303, 495–499 (2004).

22 C. Arnold, I. Tahmaz, M.-L. Chapon, H. Maayouf, V. Luchnikov, J.-L. Milan, F. Borghi, and L. Pieuchot, “Bending the rules: Curvature’s impact on cell biology,” BMC Biology 23, 296 (2025).

23 Y. Fu, D. H. Johnson, A. H. Beaven, A. J. Sodt, W. F. Zeno, and M. E. Johnson, “Predicting protein curvature sorting across membrane compositions,” Biophysical Journal 125, 1007–1028 (2026).

24 H. Noguchi, “Binding of curvature-inducing proteins onto biomembranes,” International Journal of Modern Physics B 36, 2230002 (2022).

25 G. Gompper and D. M. Kroll, “Triangulated-surface models of fluctuating membranes,” in Statistical Mechanics of Membranes and Surfaces, edited by D. R. Nelson, T. Piran, and S. Weinberg (World Scientific, Singapore, 2004) 2nd ed.

26 L. C.-L. Lin and F. L. H. Brown, “Brownian dynamics in fourier space: Membrane simulations over long length and time scales,” Physical Review Letters 93, 256001 (2004).

27 L. C.-L. Lin and F. L. H. Brown, “Dynamic simulations of membranes with cytoskeletal interactions,” Physical Review E 72, 011910 (2005).

28 T. Auth and G. Gompper, “Fluctuation spectrum of membranes with anchored linear and star polymers,” Physical Review E 72, 031904 (2005).

29 E. Reister-Gottfried, S. M. Leitenberger, and U. Seifert, “Hybrid simulations of lateral diffusion in fluctuating membranes,” Physical Review E 75, 011908 (2007).

30 S. M. Leitenberger, E. Reister-Gottfried, and U. Seifert, “Curvature coupling dependence of membrane protein diffusion coefficients,” Langmuir 24, 1254–1261 (2008).

31 E. Reister-Gottfried, S. M. Leitenberger, and U. Seifert, “Diffusing proteins on a fluctuating membrane: Analytical theory and simulations,” Physical Review E 81, 031903 (2010).

32 A. R. Evans, M. S. Turner, and P. Sens, “Interactions between proteins bound to biomembranes,” Physical Review E 67, 041907 (2003).

33 O. Farago, “Mode excitation monte carlo simulations of mesoscopically large membranes,” The Journal of Chemical Physics 128, 184105 (2008).

34 C. Bär, Elementary Differential Geometry (Cambridge University Press, Cambridge, 2010).

35 N. Gouliaev and J. F. Nagle, “Simulations of a single membrane between two walls using a monte carlo method,” Physical Review E 58, 881–888 (1998).

36 A. Tröster, “Monte carlo simulation in fourier space,” Computer Physics Communications 179, 30–33 (2008).

37 W. Tang, X. Chen, and R. Zhang, “Fourier-space monte carlo simulations of two-dimensional nematic liquid crystals,” The Journal of Chemical Physics 161, 194902 (2024).

38 A. Tröster, “High-precision fourier monte carlo simulation of crystalline membranes,” Physical Review B 87, 104112 (2013).

39 B. J. Reynwar, G. Illya, V. A. Harmandaris, M. M. Müller, K. Kremer, and M. Deserno, “Aggregation and vesiculation of membrane proteins by curvature-mediated interactions,” Nature 447, 461–464 (2007).

40 E. A. Cino and D. P. Tieleman, “Curvature footprints of transmembrane proteins in simulations with the Martini force field,” The Journal of Physical Chemistry B 128, 5987–5994 (2024).

41 A. Tröster, “Fourier monte carlo implementation guide,” Physics Procedia 53, 96–103 (2014).

42 N. Ramakrishnan, P. B. Sunil Kumar, and R. Radhakrishnan, “Mesoscale computational studies of membrane bilayer remodeling by curvature-inducing proteins,” Physics Reports 543, 1–60 (2014).

43 D. M. Kroll and G. Gompper, “The conformation of fluid membranes: Monte carlo simulations,” Science 255, 968–971 (1992).

44 M. Siggel, S. Kehl, K. Reuter, J. Köfinger, and G. Hummer, “Trimem: A parallelized hybrid monte carlo software for efficient simulations of lipid membranes,” The Journal of Chemical Physics 157, 174801 (2022).

45 S. H. Mazharimousavi, S. D. Forghani, and S. N. Abtahi, “Generalized monge gauge,” International Journal of Geometric Methods in Modern Physics 14, 1750062 (2017).

46 J. C. Stachowiak, E. M. Schmid, C. J. Ryan, H. S. Ann, D. Y. Sasaki, M. B. Sherman, P. L. Geissler, D. A. Fletcher, and C. C. Hayden, “Membrane bending by protein-protein crowding,” Nature Cell Biology 14, 944–949 (2012).

47 C. E. Shannon, “Communication in the presence of noise,” Proceedings of the IRE 37, 10–21 (1949).

48 T. V. S. Krishnan, S. L. Das, and P. B. Sunil Kumar, “Models for membrane curvature sensing of curvature generating proteins,” (2019), arXiv:1910.09157 [cond-mat.soft].

49 L. Á. Larios-Cárdenas and F. Gibou, “Machine learning algorithms for three-dimensional mean-curvature computation in the level-set method,” Journal of Computational Physics 478, 111995 (2023).

50 E. Lindahl and O. Edholm, “Mesoscopic undulations and thickness fluctuations in lipid bilayers from molecular dynamics simulations,” Biophysical Journal 79, 426–433 (2000).

51 R. Goetz, G. Gompper, and R. Lipowsky, “Mobility and elasticity of self-assembled membranes,” Physical Review Letters 82, 221–224 (1999).

52 R. Lipowsky, “Remodeling of membrane shape and topology by curvature elasticity and membrane tension,” Advanced Biology 6, 2101020 (2022).

53 W. Pezeshkian and J. H. Ipsen, “Mesoscale simulation of biomembranes with FreeDTS,” Nature Communications 15, 548 (2024).

54 A. H. Bahrami and G. Hummer, “Formation and stability of lipid membrane nanotubes,” ACS Nano 11, 9558–9565 (2017).

55 N. Ramakrishnan, P. B. Sunil Kumar, and J. H. Ipsen, “Membrane-mediated aggregation of curvature-inducing nematogens and membrane tubulation,” Biophysical Journal 104, 1018–1028 (2013).

56 L. N. Trefethen, Spectral Methods in MATLAB (Society for Industrial and Applied Mathematics, Philadelphia, PA, 2000).

57 J. P. Boyd, Chebyshev and Fourier Spectral Methods, 2nd ed. (Dover Publications, Mineola, NY, 2001).

58 G. Hummer, “The numerical accuracy of truncated ewald sums for periodic systems with long-range coulomb interactions,” Chemical Physics Letters 235, 297–302 (1995).

59 N. Metropolis, A. W. Rosenbluth, M. N. Rosenbluth, A. H. Teller, and E. Teller, “Equation of state calculations by fast computing machines,” The Journal of Chemical Physics 21, 1087–1092 (1953).

60 E. G. Brandt, A. R. Braun, J. N. Sachs, J. F. Nagle, and O. Edholm, “Interpretation of fluctuation spectra in lipid bilayer simulations,” Biophysical Journal 100, 2104–2111 (2011).

