## Supplementary Information file for "Fourier Monte Carlo Simulations of Membrane Shape Mechanics and Protein-Mediated Membrane Remodeling"



(Dated: 9 November 2026)



[a)] Electronic mail: bhaskara@fias.uni-frankfurt.de

### Supplementary Information

This document contains

- Supplementary Texts S1–S4
- Supplementary Figures S1–S11
- Supplementary Tables S1–S2

### S1. SUPPLEMENTARY TEXTS

#### Text S1. Fourier coefficient-space sampling

The coefficient-space sampler retains a finite set of non-negative reciprocal-index pairs $(n, m)$ and represents each retained mode with the real Fourier families $\alpha_{nm}$, $\beta_{nm}$, $\gamma_{nm}$, and $\delta_{nm}$, corresponding to cosine-cosine, cosine-sine, sine-cosine, and sine-sine basis functions, respectively. Zero and degenerate sine modes are locked, while active, implied, truncated, and locked entries are recorded explicitly in the reciprocal-index masks. This distinction is required when comparing individual coefficient powers with shell-averaged powers, and we illustrate it for single-coefficient, constant-$q$-shell, and global proposal classes (**Fig. S1a,b**).

For an active coefficient $c_a$, the sampler generates the symmetric Gaussian proposal described in Appendix C. Its width is $s_a = m(q_s)s_a^{(0)}$, where $q_s$ is the shell of coefficient $a$. For scalar-width runs, $s_a = s_c$ for all coefficients. For tuned runs, $m(q_s)$ is adapted during burn-in, and the resulting $s_a$ values are frozen during production. The Gaussian proposal is symmetric, $p(\eta) = p(-\eta)$. The implementation supports single-coefficient, constant-$q$-shell, and global moves. Shell and global moves apply independent Gaussian perturbations to the selected coefficient set.

To determine whether shell-dependent proposal widths improve sampling efficiency, we compare single-coefficient simulations using either one scalar width for all modes or a width tuned separately for each $q$-shell. We report area diagnostics separately from proposal diagnostics. The sampled excess area is

$$\epsilon_A(t) = \frac{A[h(t)] - A_p}{A_p}, \tag{S1}$$

whereas the energetic contribution of a harmonic area restraint is

$$E_{\text{area}}^{\text{harm}}(t) = \frac{K_A}{2A_0} \left[A[h(t)] - A_0\right]^2. \tag{S2}$$

The first quantity tests whether the sampled configurations remain within the intended geometric ensemble, whereas $E_{\text{area}}^{\text{harm}}$ measures the energetic cost of deviations from the restraint target. The energy components fluctuate around stationary levels in both simulations without a secular drift, but the tuned simulation reaches its stationary bending-energy level more rapidly, indicating faster relaxation of the dominant bending contribution. The area observables likewise remain localized around their reference values, showing that the proposal-width choice does not produce a detectable drift in the area ensemble (**Fig. S2a,b**).

The mode-resolved diagnostics identify the tuning effect. The fixed-width simulation shows slower, less uniform relaxation of the shell powers, particularly for the softest long-wavelength modes, whereas the shell-dependent widths bring the retained shells to stationary behavior on more comparable timescales (**Fig. S2c**). Further, the selected coefficient trajectories remain bounded and stationary after equilibration in both simulations, providing a mode-level check that tuning does not introduce systematic drift (**Fig. S2d**). The autocorrelation times are broadly distributed for the scalar-width simulation but become more narrowly distributed after shell-dependent tuning, indicating improved mixing across the retained Fourier spectrum (**Fig. S2e**). Shell-dependent widths are tuned during burn-in and then held fixed during production, leaving the symmetric Metropolis kernel and target equilibrium distribution unchanged. Therefore, the observed difference reflects improved sampling efficiency (**Fig. S2**).

#### Text S2. Elastic and thermodynamic validation of the membrane MC model

In long MC runs starting from $h(x, y) = 0$, the flat membrane patch evolves into a thermally undulating membrane patch with zero imposed internal real-area multiplier, $\sigma = 0$ (**Fig. S3a**). Using a finite positive internal area multiplier $\sigma = 0.25\,k_BT/\text{nm}^2$, visibly suppresses long-wavelength undulations (**Fig. S3b**). In independent replicates ($n = 3$), the bending energy, metric-measure energy $E_{\text{mme}}$, and membrane area equilibrate for both $\sigma = 0$ and $\sigma = 0.25\,k_BT/\text{nm}^2$.

We validated these flat-membrane MC runs by comparing the measured weighted spectrum $S_h(q)$ and apparent recovered bending rigidity $\kappa_{\text{eff}}(q)$ with the small-slope theoretical prediction (see **Appendix**). With the metric-measure correction included, the harmonic reference spectrum is

$$S_h^{\text{th}}(q) = \langle w_a c_a^2 \rangle_q = \frac{k_BT}{A_p \left(\kappa q^4 + \sigma_{\text{harm}} q^2\right)}, \tag{S3}$$

where

$$\sigma_{\text{harm}} = \sigma + \sigma_{\text{mme}}, \qquad \sigma_{\text{mme}} = \frac{k_BT\, w_m}{\Delta x \Delta y}. \tag{S4}$$

This distinction avoids interpreting the $\sigma = 0$ run as having a strictly zero harmonic $q^2$ coefficient when the Monge metric-measure correction is active. For the present grid and retained Fourier basis, $w_m = N_{\text{active}}/N_{\text{grid}} = 224/10000 = 0.0224$, giving $\sigma_{\text{mme}} = 0.0224\,k_BT/\text{nm}^2$ for $\Delta x = \Delta y = 1\,\text{nm}$. Thus, the $\sigma = 0$ ensemble has zero imposed internal area multiplier but retains the finite metric-measure contribution $\sigma_{\text{mme}}$ in the harmonic reference spectrum. The strictly tensionless $q^{-4}$ limit applies when $\sigma_{\text{harm}} = 0$.

Height fluctuations measured from our MC runs follow this small-slope harmonic prediction for both ensembles (**Fig. S3c**). By inverting the height fluctuation spectra, we recover a bending rigidity close to the imposed $\kappa = 20\,k_BT$ over the well-resolved central $q$-range (**Fig. S3d**), and for the finite-$\sigma$ ensemble, we also recover the imposed internal-area multiplier after accounting for $\sigma_{\text{mme}}$ (**Fig. S3e**). The lowest-$q$ modes show the largest deviations because they decorrelate slowly in finite trajectories. Therefore, bending-rigidity and internal area-multiplier recovery are evaluated from the well-resolved intermediate-$q$ range rather than from the slowest modes alone.

We analyze thermodynamic sampling across MC temperatures using the temperature-dependent metric-measure correction explicitly. By writing energies in units of $k_B T_0$, $E_0$ denotes the temperature-independent part of the recorded energy,

$$E_0 \equiv E_{\text{tot}} - E_{\text{mme}}, \qquad E_{\text{mme}}(h, T_{\text{MC},i}) = \frac{T_{\text{MC},i}}{T_0} \Phi_{\text{mme}}(h), \tag{S5}$$

where, for the Monge metric correction used here,

$$\Phi_{\text{mme}}(h) = \frac{w_m}{2} \sum_{\ell} \ln g_\ell(h). \tag{S6}$$

Equivalently, in dimensional units, the metric-measure contribution is $k_B T_{\text{MC},i} \Phi_{\text{mme}}$. The configuration distribution sampled at temperature $T_{\text{MC},i}$ can therefore be written as

$$p_i(h) = \frac{\exp\left[-\beta_i E_0(h) - \Phi_{\text{mme}}(h)\right]}{Z_i}, \qquad \beta_i = \frac{T_0}{T_{\text{MC},i}}, \tag{S7}$$

where energies are expressed in units of $k_B T_0$. Thus, the explicit temperature dependence of $E_{\text{mme}}$ represents a common metric-measure factor rather than a temperature-dependent change in the sampled target measure. Defining the corresponding metric-measure-weighted density of states as

$$\Omega_\Phi(E_0) = \int \mathcal{D}h \, \exp[-\Phi_{\text{mme}}(h)] \delta\left(E_0 - E_0[h]\right), \tag{S8}$$

the marginal energy distribution is

$$p_i(E_0) \equiv p(E_0|T_{\text{MC},i}) = \frac{\Omega_\Phi(E_0) \exp(-\beta_i E_0)}{Z_i}. \tag{S9}$$

The corresponding density-of-states transform is

$$\ln \Omega_\Phi(E_0) = \ln p_i(E_0) + \beta_i E_0 - \beta_i G_i, \tag{S10}$$

where $G_i = -\beta_i^{-1} \ln Z_i$. Hence, $-\beta_i G_i = \ln Z_i$ is the unknown normalization for histogram (i), and the additive constant in $\ln \Omega_\Phi$ is arbitrary. Standard WHAM is therefore applied to $E_0$, rather than to $E_{\text{tot}}$, because $E_{\text{tot}}$ contains the explicitly temperature-dependent term $E_{\text{mme}}$.

The conditional $E_0$ histograms span the relevant energy range and broaden as the sampling temperature increases (**Fig. S4a**). After removal of $E_{\text{mme}}$, the transformed histograms collapse onto a common metric-measure-weighted density of states, $\ln \Omega_\Phi(E_0) +$ const. (**Fig. S4b**). This collapse supports Boltzmann sampling of the intended membrane measure across the temperature ladder, while avoiding the incorrect interpretation of $E_{\text{tot}}$ as a common temperature-independent energy coordinate. For binned histograms, adjacent temperature-window overlap is computed from the normalized probabilities $p_{i,b}$,

$$O_{i,i+1} = \sum_b \min\left[p_{i,b}, p_{i+1,b}\right], \tag{S11}$$

where $\sum_b p_{i,b} = 1$. In the continuous limit, this corresponds to

$$O_{i,i+1} = \int \min\left[p_i(E_0), p_{i+1}(E_0)\right], dE_0. \tag{S12}$$

The adjacent windows show increasing overlap toward the high-temperature end of the ladder, although the lowest-temperature pair is the least strongly constrained (**Fig. S4c**). The RMS residuals from the common $\Omega_\Phi(E_0)$ estimate remain of order (0.1)–(0.2) over the sampled ladder (**Fig. S4d**). Together with the spectrum and area-control diagnostics above, these results provide an independent consistency check that the MC sampler follows the intended Boltzmann target with the metric-measure correction.

#### Text S3. Monge-gauge anharmonicity, controlled excess area and uniform spontaneous-curvature responses

We use a common configuration-wise comparison to quantify the anharmonicity of the exact nonlinear Monge-gauge energy. For $g = 1 + |\nabla h|^2$, the exact geometric quantities are

$$dA = \sqrt{g}\, d^2r, \qquad 2H = -\nabla \cdot \left(\frac{\nabla h}{\sqrt{g}}\right), \tag{S13}$$

and the sampled bending energy is

$$E_{\text{bend}}^{\text{ex}} = \frac{\kappa}{2} \int_{A_p} (2H - C_{0,\text{mem}})^2 \sqrt{g}\, d^2r. \tag{S14}$$

The projected-area harmonic reference uses the small-slope curvature $\nabla^2 h$,

$$E_{\text{geom}}^{\text{harm}} = \frac{\kappa}{2} \int_{A_p} (\nabla^2 h)^2\, d^2r, \qquad E_{\text{geom}}^{\text{ex}} = \frac{\kappa}{2} \int_{A_p} (2H)^2 \sqrt{g}\, d^2r. \tag{S15}$$

For consistency with the exact energy, the harmonic comparison energy is

$$E_{\text{bend}}^{\text{harm}} = E_{\text{geom}}^{\text{harm}} + \frac{\kappa C_{0,\text{mem}}^2}{2} A_p. \tag{S16}$$

Expanding the exact expression gives the signed correction

$$\begin{aligned} \Delta E_{\text{anh}} &\equiv E_{\text{bend}}^{\text{harm}} - E_{\text{bend}}^{\text{ex}} \\ &= \Delta E_{\text{geo}} + \Delta E_{\text{lin}} + \Delta E_{\text{sp.area}}, \end{aligned} \tag{S17}$$

with

$$\begin{aligned} \Delta E_{\text{geo}} &= E_{\text{geom}}^{\text{harm}} - E_{\text{geom}}^{\text{ex}}, \\ \Delta E_{\text{lin}} &= \kappa C_{0,\text{mem}} \int_A 2H\, dA, \\ \Delta E_{\text{sp.area}} &= \frac{\kappa C_{0,\text{mem}}^2}{2} (A_p - A). \end{aligned} \tag{S18}$$

For periodic boundary conditions, the cross-term proportional to $\int_A \nabla^2 h\, d^2r$ vanishes.

The corresponding dimensionless magnitude,

$$\mathcal{I}_{\mathrm{anh}} = \frac{|\Delta E_{\mathrm{anh}}|}{E_{\mathrm{bend}}^{\mathrm{ex}}}, \tag{S19}$$

for $E_{\mathrm{bend}}^{\mathrm{ex}} > 0$, is a direct indicator of the relative importance of nonlinear Monge-gauge corrections for each sampled configuration. The panels show the dimensional components in units of $k_BT$, while $\mathcal{I}_{\mathrm{anh}}$ provides their common normalized interpretation. The harmonic expressions are used only as post hoc reference limits for quantifying anharmonicity.

We quantified responses to imposed excess area and uniform bulk membrane spontaneous curvature by tracking the sampled real area, excess area, bending energy, height fluctuations, shell-resolved fluctuation spectra, and anharmonic energy corrections. To obtain controlled-area ensembles, we used harmonic real-area restraints for target excess areas together with an unrestrained thermal baseline.

$$\epsilon_A^{\mathrm{target}} = (A_0 - A_p)/A_p > 0, \tag{S20}$$

The sampled surfaces show increasing out-of-plane undulations as the imposed excess area is increased (**Fig. S5a**). The unrestrained baseline retains a finite thermal excess area of approximately 1.1%, whereas the restrained ensembles sample close to their prescribed targets (**Fig. S5b**). Area recovery is quantified as $\epsilon_A(t) = [A[h(t)] - A_p]/A_p$. Across all the restrained simulations, the sampled mean excess areas remain slightly below the nominal targets but are tightly localized, indicating stable area control.

Increasing excess area increases both height roughness and bending energy. In replicate runs, $h_{\mathrm{rms}}$ rises from approximately 1.46 nm in the unrestrained baseline to 2.89, 4.62, 7.00, and 10.50 nm for $\epsilon_A^{\mathrm{target}} = 0.025$, 0.05, 0.10, and 0.20, respectively. The corresponding bending energy increases from approximately $113\,k_BT$ to 128, 146, 177, and $226\,k_BT$ (**Fig. S5c**). The shell-resolved fluctuation spectra show that additional excess area is stored primarily in long-wavelength modes, with progressively smaller separation between the curves at larger $q$ (**Fig. S5d**). For the excess-area series, $C_{0,\mathrm{mem}} = 0$, the anharmonicity correction is dominated by $\Delta E_{\mathrm{geo}}$, the difference between the harmonic projected-area curvature energy and the exact nonlinear Monge bending energy (**Fig. S5e**). The linear-curvature and spontaneous-curvature area terms vanish identically in this limit, providing an internal check on the decomposition.

To test the response to uniform bulk membrane spontaneous curvature, $C_{0,\mathrm{mem}}$, we performed MC runs at fixed $\epsilon_A^{\mathrm{target}} = 0.10$ while varying $C_{0,\mathrm{mem}}$ over positive and negative values. Representative equilibrated surfaces show only modest morphology changes across this series (**Fig. S6a**). The area-weighted signed mean curvature is calculated as

$$\overline{2H}_A(t) = \frac{1}{A[h(t)]} \int_{A[h(t)]} 2H\,dA. \tag{S21}$$

For a periodic single-valued Monge surface, the absence of a $q = 0$ height-curvature mode implies $\int_{A_p} \nabla^2 h\,dx\,dy = 0$ in the small-slope limit. Consequently, a uniform spontaneous curvature cannot be represented as a uniform quadratic height mode. At finite slopes, $\int_A 2H\,dA$ is not a topological invariant, so the residual $\delta\overline{2H}_A$ is treated as a numerical and sampling diagnostic. We therefore plot the residual

$$\delta\overline{2H}_A \equiv \overline{2H}_A - 0. \tag{S22}$$

After pooling positive and negative $C_{0,\mathrm{mem}}$ values at equal $|C_{0,\mathrm{mem}}|$, the residuals remain centered near zero, with only small finite-grid and quadrature deviations (**Fig. S6b**). These residuals do not indicate a macroscopic induced curvature. Further, we measured the bending-energy changes relative to the $C_{0,\mathrm{mem}} = 0$ reference using same-seed differences,

$$\Delta\langle E_{\mathrm{bend}}\rangle = \langle E_{\mathrm{bend}}(C_{0,\mathrm{mem}})\rangle - \langle E_{\mathrm{bend}}(0)\rangle. \tag{S23}$$

The resulting energy penalty increases approximately quadratically with $C_{0,\mathrm{mem}}^2$ and follows the frustrated-response estimate

$$\Delta\langle E_{\mathrm{bend}}\rangle \simeq \frac{\kappa\langle A\rangle_{C_{0,\mathrm{mem}}=0}}{2} C_{0,\mathrm{mem}}^2, \tag{S24}$$

because the periodic membrane cannot accommodate a uniform spontaneous curvature through a nonzero net mean curvature (**Fig. S6c**). Moreover, the full shell-resolved spectra remain largely overlapping across the spontaneous-curvature series. Only weak, mode-dependent differences are visible at the longest wavelengths, with no strong $C_{0,\mathrm{mem}}$-dependent redistribution of fluctuation power (**Fig. S6d**). This analysis indicates that the dominant response is an energetic quadratic penalty, accompanied by only a weak modification of the fluctuation spectrum. Furthermore, the anharmonicity decomposition provides a consistent interpretation of these results. The geometric correction remains comparable across the $C_{0,\mathrm{mem}}$ ladder because the controlled excess area and fluctuation spectrum change only weakly (**Fig. S6e**). The linear-curvature contribution remains near the periodic-boundary prediction of zero, while the spontaneous-curvature area term becomes increasingly negative with $C_{0,\mathrm{mem}}^2$ because the sampled membrane area exceeds the projected area. These findings confirm that the simulations use the exact nonlinear Monge-gauge energy during sampling.

#### Text S4. Initial-shape relaxation analysis

We tested the relaxation of membrane shapes by initializing MC runs using the same membrane Hamiltonian starting from five different periodic height fields used to define the initial surface (as defined in the main text): a flat membrane, a sinusoidal surface (cosine-product), a saddle-shaped surface (sine-product), a periodic Gaussian bump, and a Gaussian ridge. We quantified shape relaxation in MC runs using real-space and Fourier-space shape overlap metrics. For a sampled height field $h(x, y, t)$, the deviation from the mean-height field of the grid is

$$\delta h(x, y, t) = h(x, y, t) - \langle h(x, y, t)\rangle_{x,y}. \tag{S25}$$

The frame-fixed height overlap is computed as the normalized overlap with the deviations of the initial field,

$$C_{\mathrm{fixed}}(t) = \frac{\langle \delta h(x, y, t)\, \delta h(x, y, 0)\rangle_{x,y}}{\langle \delta h(x, y, t)^2\rangle_{x,y}^{1/2} \langle \delta h(x, y, 0)^2\rangle_{x,y}^{1/2}}. \tag{S26}$$

To distinguish loss of shape memory from lateral translation under PBC, a translation-corrected correlation is computed:

$$C_{\mathrm{PBC}}(t) = \max_{\Delta x, \Delta y} \frac{\langle \delta h(x + \Delta x, y + \Delta y, t)\, \delta h(x, y, 0) \rangle_{x,y}}{\langle \delta h(x, y, t)^2 \rangle_{x,y}^{1/2} \, \langle \delta h(x, y, 0)^2 \rangle_{x,y}^{1/2}}. \tag{S27}$$

The maximum is taken over all $N_x N_y$ periodic grid translations. Rotations by $90^\circ$ and sign changes $h \to -h$ are not included. The variable $t$ denotes the MC-step index.

Fourier-shell overlap was computed from the weighted shell power

$$S_s(t) = \sum_{a \in s} w_a c_a(t)^2, \qquad s = n^2 + m^2, \tag{S28}$$

where $c_a(t)$ is an active real Fourier coefficient and $w_a$ is the corresponding real-basis normalization weight. The zero mode, $s = 0$, is excluded. For the square periodic patches used here, $s = n^2 + m^2$ labels degenerate wave-vector shells with $q_s = (2\pi/L)\sqrt{s}$. The normalized shell-power overlap with the initial state is

$$C_{\mathrm{shell}}(t) = \frac{\sum_s S_s(t) S_s(0)}{\left[\sum_s S_s(t)^2\right]^{1/2} \left[\sum_s S_s(0)^2\right]^{1/2}}. \tag{S29}$$

As additional relaxation observables, we monitored the sampled excess-area fraction, bending energy, and height roughness

$$h_{\mathrm{rms}}(t) = \left\langle \left[ h(x, y, t) - \langle h(x, y, t) \rangle_{x,y} \right]^2 \right\rangle_{x,y}^{1/2}. \tag{S30}$$

To assess the convergence of MC simulations, a common late-time reference $h^{\text{late ref.}}(x, y)$ and $S_s^{\text{late ref.}}$ were constructed from the final 100 frames of all trajectories to quantify the PBC-optimized real-space correlation and the shell-power correlation, respectively. Each metric or scalar observable is first computed for each seed, and the plotted mean and uncertainty are then computed across the three independent replicates.

#### S2. SUPPLEMENTARY FIGURES

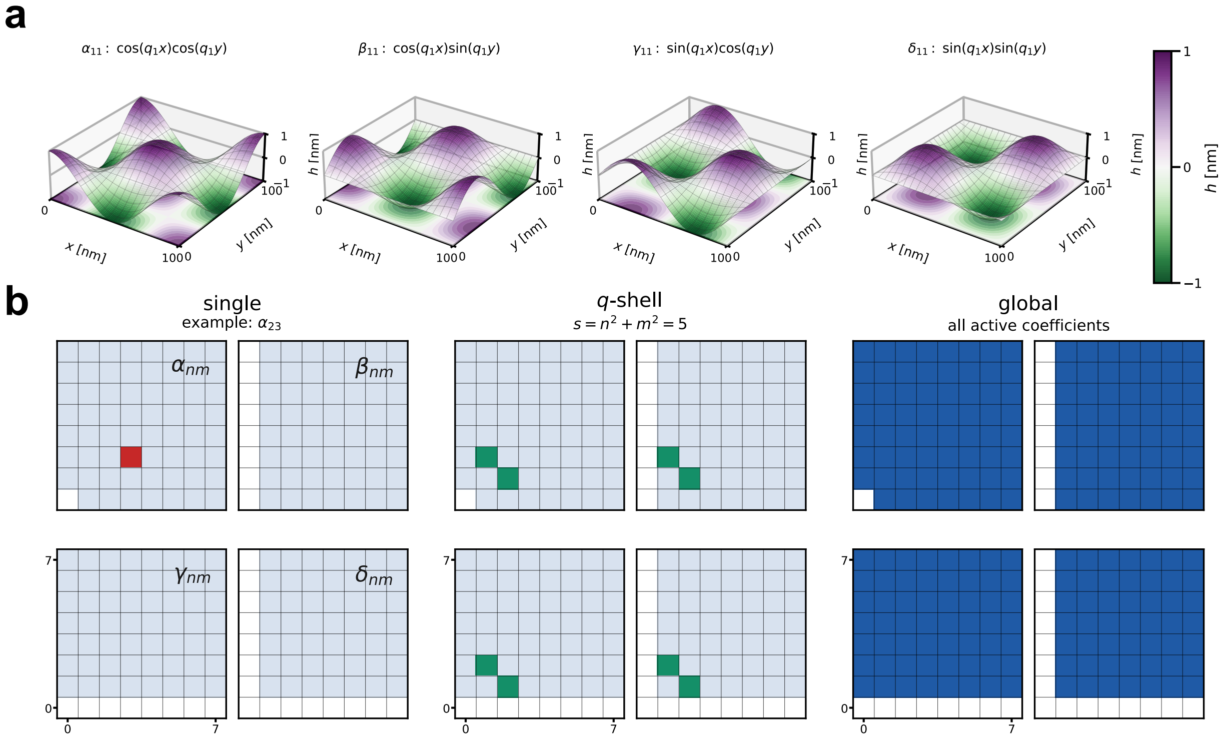


FIG. S1. **Real Fourier basis functions and coefficient-space MC moves.** (**a**) The four real Fourier basis families associated with the retained $(n, m) = (1, 1)$ mode are shown as unit-amplitude height fields: $\alpha_{11} \cos(q_1 x) \cos(q_1 y)$, $\beta_{11} \cos(q_1 x) \sin(q_1 y)$, $\gamma_{11} \sin(q_1 x) \cos(q_1 y)$, and $\delta_{11} \sin(q_1 x) \sin(q_1 y)$, where $q_i = 2\pi i/L_i$. The surfaces are plotted over the periodic $100 \times 100$ $\mathrm{nm}^2$ frame and colored by the local height $h(x, y)$. (**b**) Representative proposal masks for the four coefficient matrices $(\alpha, \beta, \gamma, \delta)$ with $N_q = 8$. The single-coefficient move updates one selected coefficient, illustrated by $\alpha_{23}$; the integer-shell move updates all coefficients associated with $s = n^2 + m^2 = 5$, corresponding to the $(1, 2)$ and $(2, 1)$ index pairs; and the global move updates all active coefficients. Uncolored entries denote locked or degenerate modes, including the zero-sine modes. For $N_q = 8$, the implementation stores $4N_q^2 = 256$ coefficient entries, of which 224 are active.

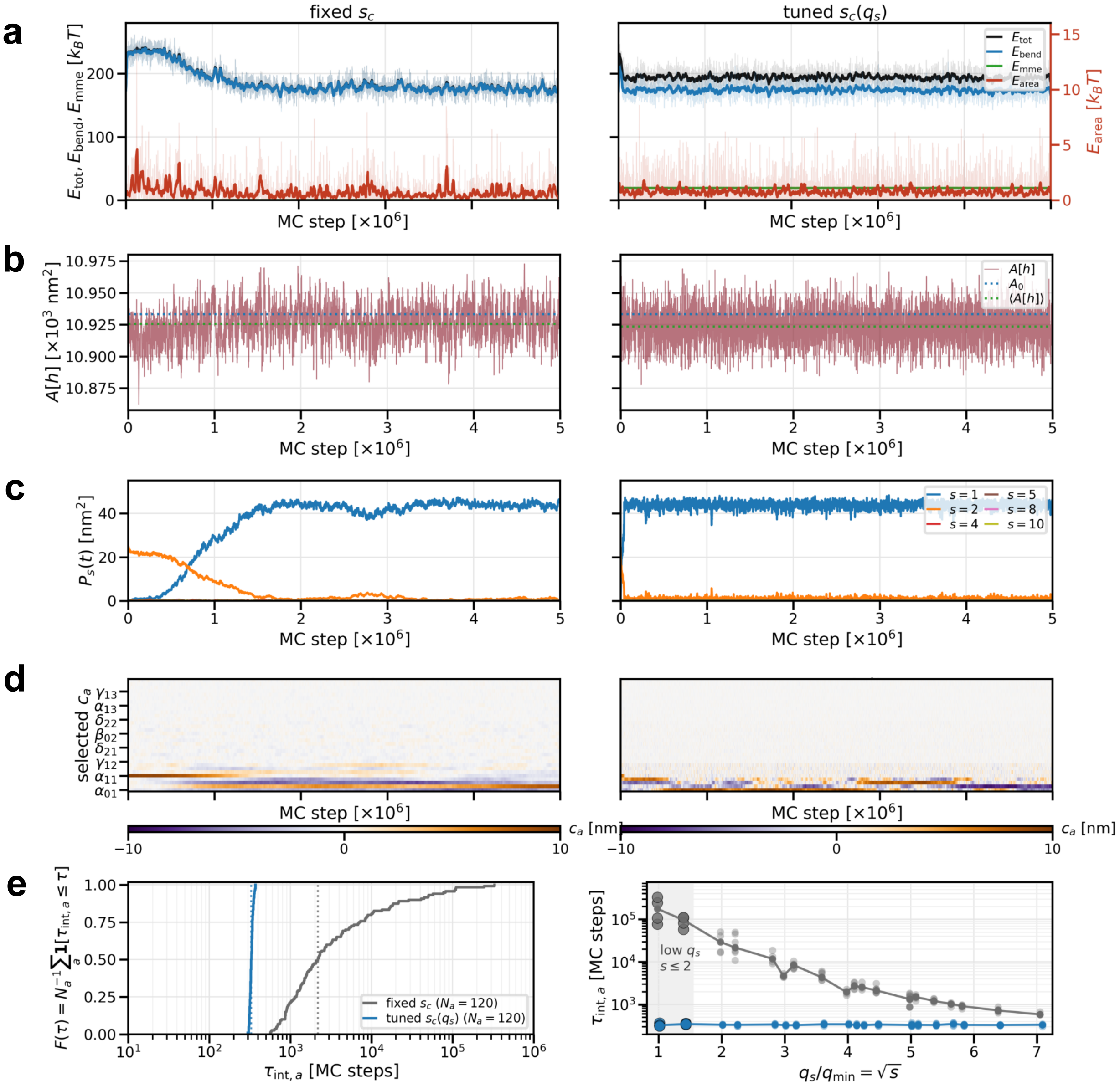


FIG. S2. **Sampling diagnostics for fixed and shell-dependent Fourier-coefficient proposals.** Matched MC simulations initiated from the periodic cosine-product surface (See **Fig. 1**) using a fixed scalar proposal width $s_c$ (left column) and tuned shell-dependent widths $s_c(q_s)$ (right column). (**a**) Energy traces showing $E_{\text{tot}}$, $E_{\text{bend}}$, and the metric-measure contribution $E_{\text{mme}}$ on the primary axis, together with the harmonic area-restraint energy $E_{\text{area}}$ on the secondary axis. (**b**) The time trace of the real membrane area $A[h]$ sampled indicates that both proposal schemes preserve the intended area ensemble without long-time drift. (**c**) Time traces of integer-shell power $P_s(t) = \sum_{a \in s} w_a c_a^2(t)$, demonstrate that shell-dependent tuning produces more uniform relaxation across the spectrum, particularly for the long-wavelength shells. (**d**) Time traces of selected signed Fourier coefficients $c_a(t)$ show that the initially dominant coefficients relax while additional low-$q$ coefficients acquire finite amplitudes. (**e**) Integrated autocorrelation diagnostics from matched flat-membrane diagnostic runs with $N_q = 6$. All $N_a = 120$ active coefficients were included in the comparison between fixed-$s_c$ and tuned-$s_c(q_s)$ proposals. These runs used $3 \times 10^6$ MC steps, a $10^6$-step burn-in, and samples saved every 100 steps.

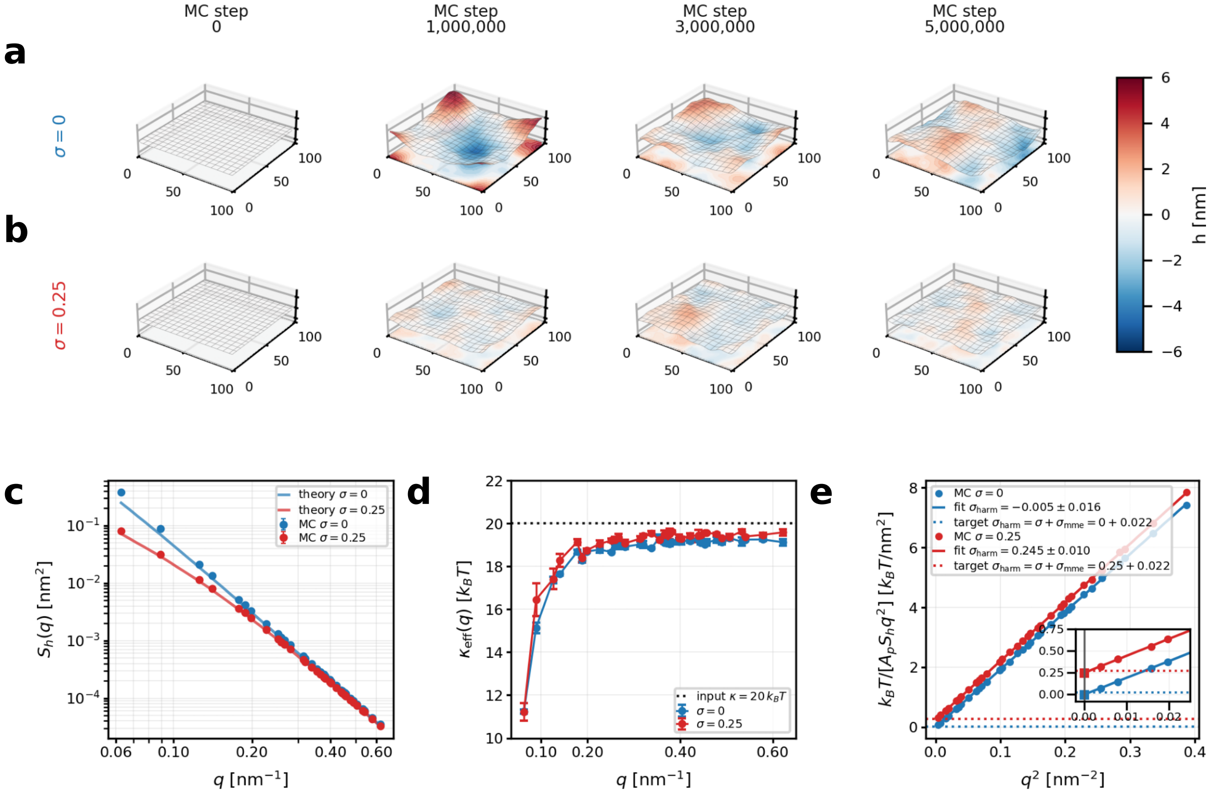



FIG. S3. **Flat-membrane validation of the Fourier-coefficient MC sampler.** (**a**) Snapshots of representative height fields from a membrane with zero imposed internal area multiplier, $\sigma = 0$, initialized from $h(x, y) = 0$ show thermal undulations. (**b**) Corresponding snapshots for a finite internal-area multiplier, $\sigma = 0.25\ k_BT/\mathrm{nm}^2$; the $\sigma q^2$ stiffness suppresses long-wavelength height fluctuations. (**c**) Weighted real-mode height fluctuation spectrum sampled in MC $S_h(q)$, compared with the small-slope Helfrich prediction $S_h^{\mathrm{th}}(q) = k_BT/[A_p(\kappa q^4 + \sigma_{\mathrm{harm}}q^2)]$, $\sigma_{\mathrm{harm}} = \sigma + \sigma_{\mathrm{mme}}$, where $\sigma_{\mathrm{mme}} = k_BT\,w_m/(\Delta x\Delta y)$ is the metric-measure contribution. (**d**) Effective bending rigidity recovered from the measured spectra. The central $q$-range plateaus near the imposed $\kappa = 20\ k_BT$ after accounting for $\sigma_{\mathrm{mme}}$. (**e**) Linearized inverse spectrum for the $\sigma = 0.25\ k_BT/\mathrm{nm}^2$ ensemble, $k_BT/[A_pS_h(q)q^2]$, whose intercept recovers $\sigma_{\mathrm{harm}}$; subtracting $\sigma_{\mathrm{mme}}$ recovers the imposed internal-area multiplier. Each ensemble contains three independent replicates, each with $5 \times 10^6$ MC steps.

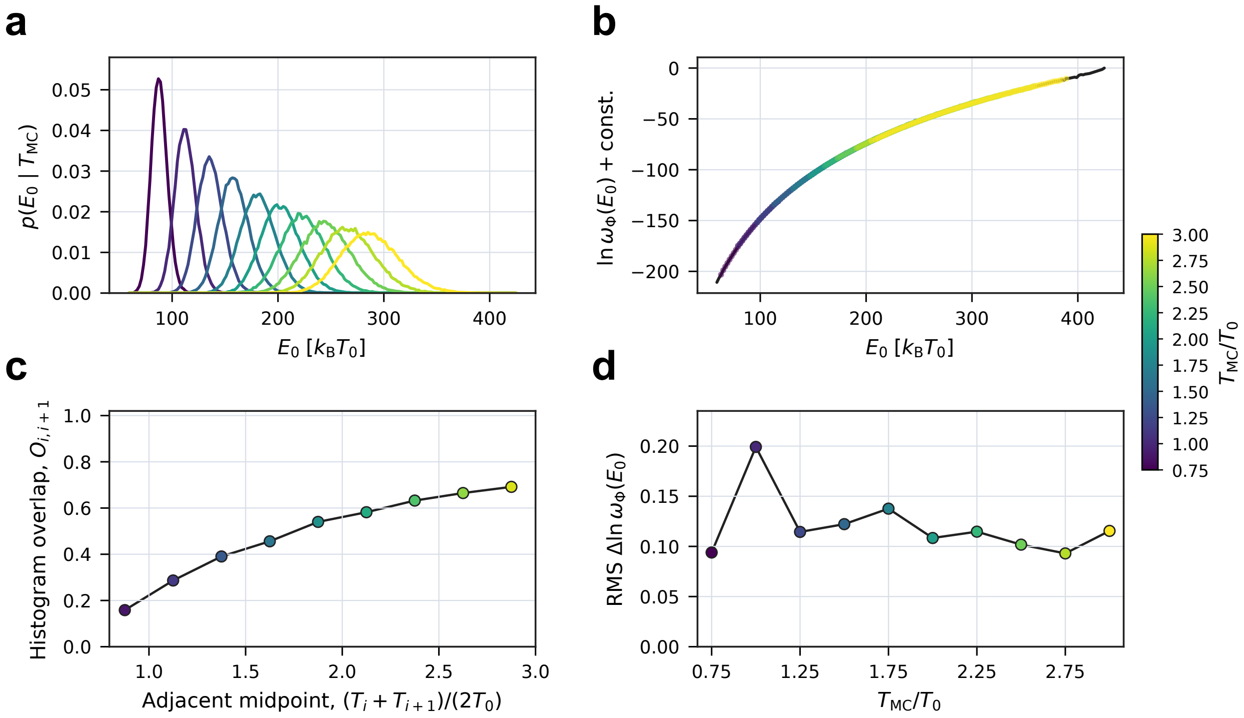


FIG. S4. **Density-of-states validation of Boltzmann sampling.** (**a**) Conditional energy distributions, $p(E_0 \mid T_{\mathrm{MC}})$, from an MC-temperature ladder $T_{\mathrm{MC}}/T_0 = 0.75, \ldots, 3.0$, where $E_0 = E_{\mathrm{tot}} - E_{\mathrm{mme}}$ by removing the explicitly temperature-dependent metric-measure contribution. Increasing $T_{\mathrm{MC}}$ shifts and broadens the sampled $E_0$ range, as expected for Boltzmann sampling of a common configurational measure. (**b**) Density-of-states collapse obtained by transforming each histogram according to $\ln \Omega_\Phi(E_0) = \ln p(E_0 \mid T_{\mathrm{MC}}) + \beta E_0 - \beta G_\beta$, with $\beta = T_0/T_{\mathrm{MC}}$ and the offsets estimated by binned WHAM. The collapse onto a common $\ln \Omega_\Phi(E_0) + \mathrm{const.}$ curve supports consistent temperature reweighting of the metric-measure-corrected Fourier-coefficient MC ensemble. (**c**) Adjacent energy-histogram overlap between neighboring MC-temperature windows, $O_{i,i+1} = \sum_b \min[p_{i,b}, p_{i+1,b}]$, where $p_{i,b}$ and $p_{i+1,b}$ are normalized probabilities in the same $E_0$ bins. Nonzero overlap confirms that neighboring temperature ensembles are connected for histogram reweighting. (**d**) RMS residuals of the transformed $E_0$ histograms relative to the WHAM estimate of $\ln \Omega_\Phi(E_0)$, plotted as a function of $T_{\mathrm{MC}}/T_0$. These residuals quantify the consistency of the density-of-states collapse across the full MC-temperature ladder. Each temperature uses three independent replicates and 20,000 samples.

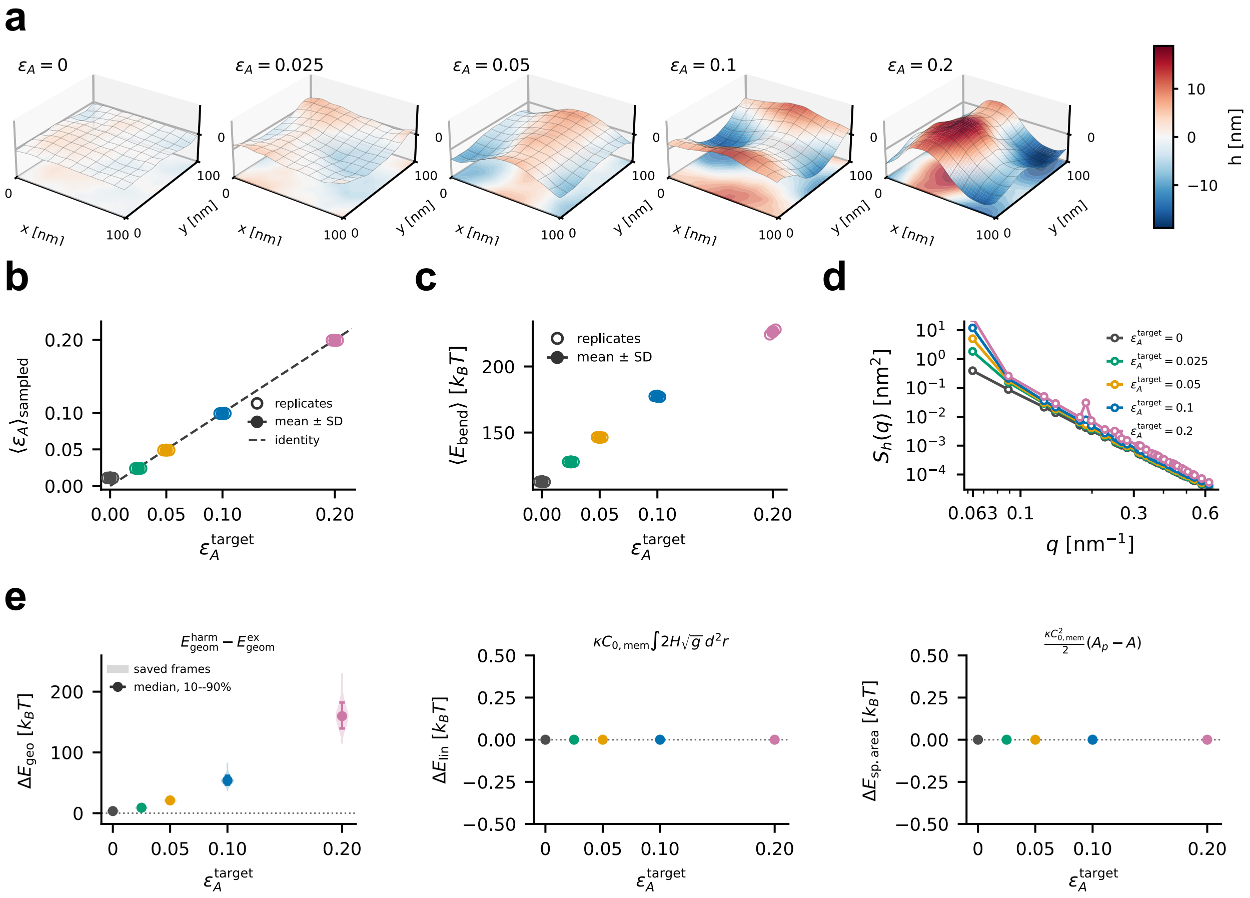


FIG. S5. **Excess area redistributes membrane shape into long-wavelength Fourier modes.** (**a**) Representative equilibrated Monge-gauge surfaces from MC simulations performed with increasing nominal excess-area, $\epsilon_A^{\mathrm{target}} = (A_0 - A_p)/A_p = [0.000, 0.025, 0.050, 0.100, 0.200]$. The $\epsilon_A^{\mathrm{target}} = 0$ condition is an unrestrained thermal baseline, whereas the four nonzero target values use harmonic area restraints. Each condition contains three independent replicates initialized from flat surfaces and uses $N_q = 8$, $\kappa = 20\ k_BT$, $\sigma = 0$, $C_{0,\mathrm{mem}} = 0$, and $K_A = 61\, k_BT/\mathrm{nm}^2$ for the restrained ensembles. Increasing the target real area while keeping the projected frame fixed allows out-of-plane undulations. (**b**) Sampled excess area versus nominal target excess area. Restrained ensembles recover the imposed targets closely, whereas the unrestrained baseline retains finite excess area due to thermal fluctuations. (**c**) Mean bending energy as a function of target excess area. The increase in bending energy shows that the additional real area is accompanied by an increasing curvature cost. (**d**) Shell-resolved height-fluctuation spectrum shows that increasing $\epsilon_A^{\mathrm{target}}$ primarily amplifies long-wavelength, low-$q$ fluctuations, while the spectra become more similar at larger $q$. (**e**) Anharmonicity decomposition evaluated on the same sampled configurations. The geometric contribution is $\Delta E_{\mathrm{geo}} = E_{\mathrm{geom}}^{\mathrm{harm}} - E_{\mathrm{geom}}^{\mathrm{ex}}$, while the linear-curvature and spontaneous-curvature area contributions are $\Delta E_{\mathrm{lin}} = \kappa C_{0,\mathrm{mem}} \int_A 2H, dA$ and $\Delta E_{\mathrm{sp.area}} = \kappa C_{0,\mathrm{mem}}^2 (A_p - A)/2$, respectively. Because $C_{0,\mathrm{mem}} = 0$ for this series, the latter two contributions vanish, and the anharmonic correction is dominated by the geometric difference between the harmonic and exact nonlinear Monge-gauge energies.

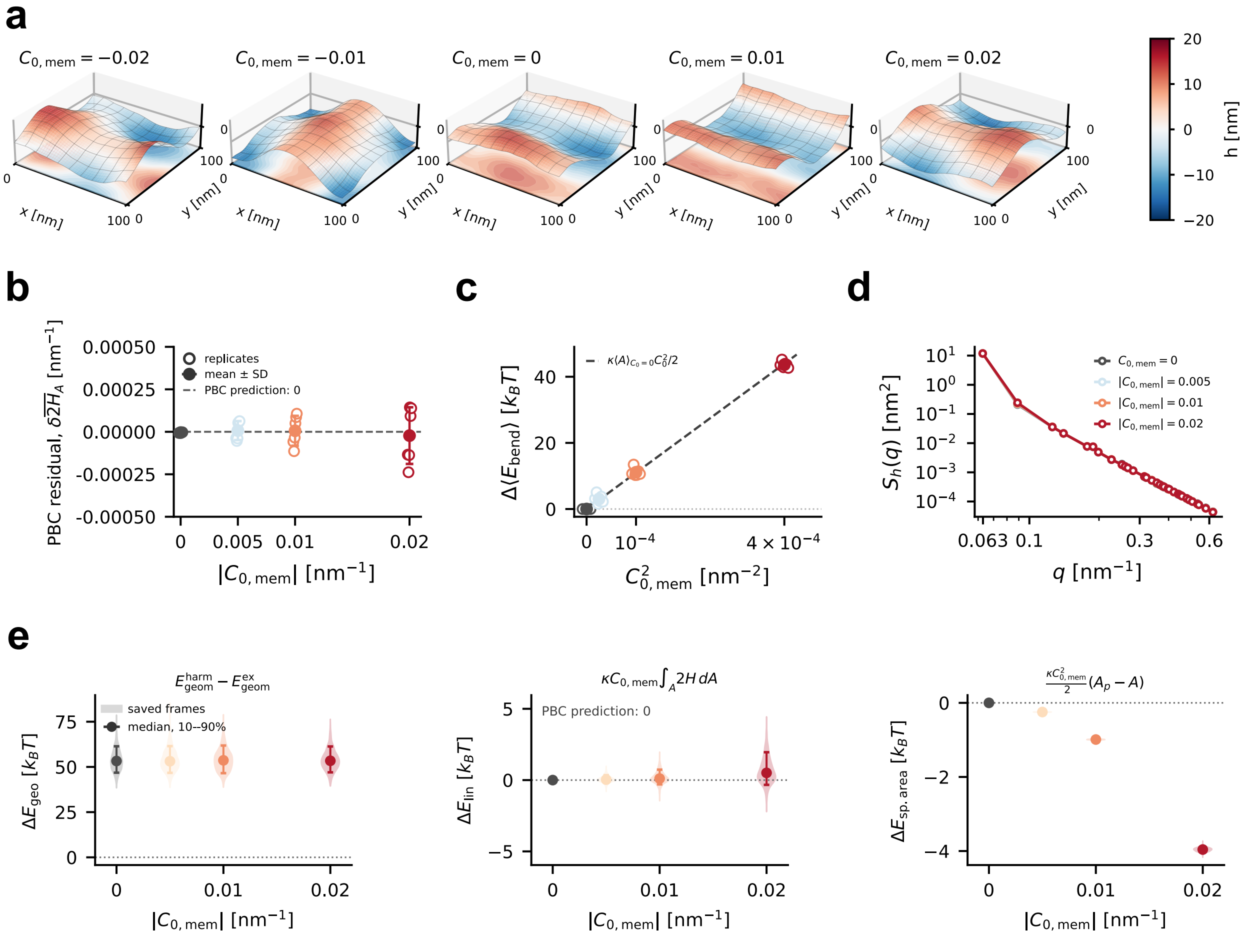


FIG. S6. **Effect of imposed uniform spontaneous curvature on a periodic Monge-gauge membrane.** (**a**) Representative equilibrated membrane height fields from simulations ($n = 3$) with $L_x = L_y = 100$ nm, $N_q = 8$, $\kappa = 20\,k_BT$, $\sigma = 0$, and a harmonic area restraint targeting $\epsilon_A^{\text{target}} = 0.10$. Representative surfaces are shown for $C_{0,\text{mem}} = [-0.02, -0.01, 0, 0.01, 0.02]$ $\text{nm}^{-1}$. (**b**) Periodic-boundary-condition curvature residual, $\delta\overline{2H}_A \equiv \overline{2H}_A = \frac{1}{A}\int_A 2H\,dA$, plotted against $|C_{0,\text{mem}}|$. Positive and negative spontaneous-curvature ensembles are pooled at equal magnitude. The residuals remain centered near zero, consistent with the periodic single-valued Monge-gauge identity indicating no macroscopic induced mean curvature. (**c**) Spontaneous-curvature-induced bending-energy difference, $\Delta\langle E_{\text{bend}}\rangle = \langle E_{\text{bend}}(C_{0,\text{mem}})\rangle - \langle E_{\text{bend}}(0)\rangle$, plotted against $C_{0,\text{mem}}^2$. The approximately quadratic increase follows the frustrated-response estimate $\kappa\langle A\rangle_{C_{0,\text{mem}}=0}C_{0,\text{mem}}^2/2$. (**d**) Shell-resolved height-fluctuation spectra, averaged over three replicates, with positive and negative spontaneous curvatures pooled at equal $|C_{0,\text{mem}}|$. The curves largely overlap, indicating only a weak or minimal spontaneous-curvature-dependent redistribution of fluctuations. (**e**) Anharmonicity decomposition evaluated on the same sampled configurations. The geometric correction, $\Delta E_{\text{geo}} = E_{\text{geom}}^{\text{harm}} - E_{\text{geom}}^{\text{ex}}$, remains approximately constant across the $C_{0,\text{mem}}$ ladder, consistent with the weak changes in excess area and fluctuation spectra. The mean linear-curvature contribution, $\Delta E_{\text{lin}} = \kappa C_{0,\text{mem}}\int_A 2H, dA$, remains near the periodic-boundary prediction of zero, while its frame-to-frame fluctuations increase with $|C_{0,\text{mem}}|$ because the residual curvature is multiplied by $C_{0,\text{mem}}$. The spontaneous-curvature area contribution, $\Delta E_{\text{sp.area}} = \kappa C_{0,\text{mem}}^2(A_p - A)/2$, becomes increasingly negative with $C_{0,\text{mem}}^2$ because the sampled real area exceeds the projected area.

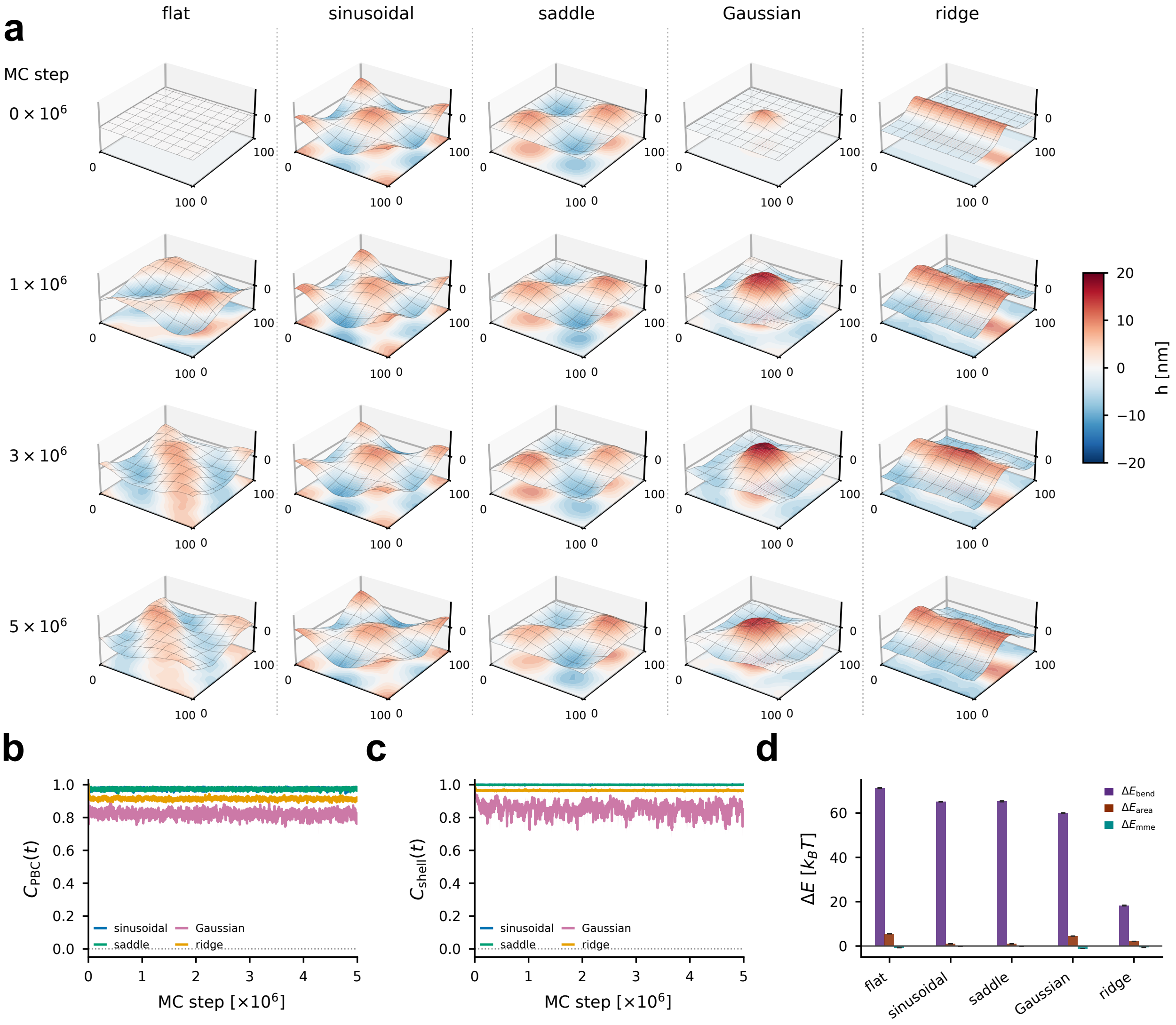



FIG. S7. **Preservation of membrane shapes under a reference restraint.** (**a**) Representative height-field snapshots for the same five periodic initial shapes used in (**Fig. 2**), evolved with the same elastic parameters, $C_{0,\mathrm{mem}} = 0$, and $\epsilon_{\mathrm{A}}^{\mathrm{target}} = 0.10$, but with the additional harmonic reference potential $E_{\mathrm{ref}}$ using $k_{\mathrm{ref}} = 0.001\, k_BT\, \mathrm{nm}^{-4}$. Columns show flat, sinusoidal, saddle, Gaussian-bump, and ridge initial states; rows show 0, 1, 3, and $5 \times 10^6$ MC steps. (**b**) Periodic-boundary-corrected overlap with initial shape, $C_{\mathrm{PBC}}(t)$, obtained by maximizing the normalized overlap with the initial height field over translations within the periodic box. (**c**) Fourier-shell overlap with initial shape, $C_{\mathrm{shell}}(t)$, comparing the normalized shell-power vector $P_s(t) = \sum_{a \in s} w_a c_a(t)^2$ with its initial value. Individual curves show means over three independent seeds, and shaded bands denote the SEM; the flat reference is omitted because its zero-height field does not define a normalized correlation. (**d**) Shape restraint redistributes the physical energy components $E_{\mathrm{bend}}$, $E_{\mathrm{area}}^{\mathrm{harm}}$, and $E_{\mathrm{mme}}$ relative to the unrestrained baseline. This is quantified by computing $\Delta E_X = \langle E_X \rangle_{\mathrm{restrained}} - \langle E_X \rangle_{\mathrm{unrestrained}}$ for $X \in \{\mathrm{bend}, \mathrm{area}^{\mathrm{harm}}, \mathrm{mme}\}$. Bars show means, and error bars denote the SEM over three seeds. Only changes in $E_{\mathrm{bend}}$, $E_{\mathrm{area}}^{\mathrm{harm}}$, and $E_{\mathrm{mme}}$ are plotted. $E_{\mathrm{ref}}$ is included in the total energy accounting but omitted from the decomposition. The post-burn-in mean reference-potential energies $\langle E_{\mathrm{ref}} \rangle$ are $120.48 \pm 0.08\, k_BT$ (flat), $7.20 \pm 0.04\, k_BT$ (sinusoidal), $7.19 \pm 0.03\, k_BT$ (saddle), $83.88 \pm 0.15\, k_BT$ (Gaussian bump), and $49.82 \pm 0.17\, k_BT$ (ridge), respectively.

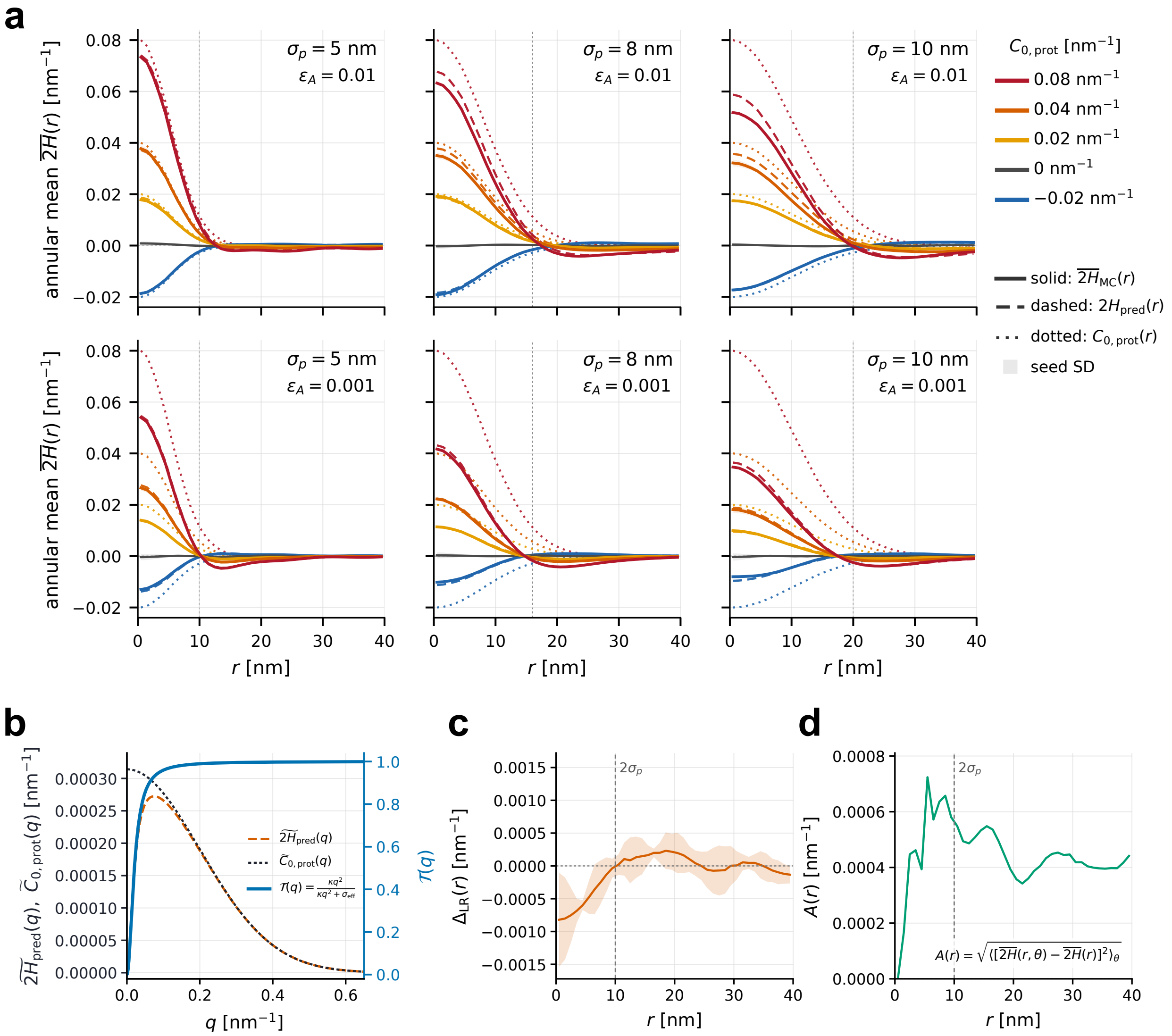


FIG. S8. **Spectral and real-space diagnostics of curvature response.** (**a**) Annular response across the available $(C_{0,\mathrm{prot}}, \sigma_p, \epsilon_A)$ grid. Rows correspond to $\epsilon_A = [0.01, 0.001]$, and columns to $\sigma_p = [5, 8, 10]$ nm. Distinct colors denote $C_{0,\mathrm{prot}} = -0.02$, 0, 0.02, 0.04, and $0.08\,\mathrm{nm}^{-1}$. Individual curves show annular seed-averaged MC response $\overline{2H}_{\mathrm{MC}}(r)$, with SD (solid with shade), the spectrum-calibrated prediction $2H_{\mathrm{pred}}(r)$ (dashed), and the imposed field $C_{0,\mathrm{prot}}(r)$ (dotted). For $C_{0,\mathrm{prot}} = 0$, the imposed and predicted fields vanish identically. **(b)** Fourier-space linear-response calibration for protein with $C_{0,\mathrm{prot}} = 0.02\,\mathrm{nm}^{-1}$ and $\sigma_p = 5\,\mathrm{nm}$, in a membrane with $\epsilon_A = 0.001$ shown in **Fig. 3c**. Projected-area-normalized Fourier amplitudes $\widetilde{2H}_{\mathrm{pred}}(q)$ and $\widetilde{C}_{0,\mathrm{prot}}(q)$ as a function of $q$. The transfer function $\mathcal{T}(q) = \kappa q^2/[\kappa q^2 + \sigma_{\mathrm{eff}}]$ (right axis, blue), where $\kappa = 20\,k_{\mathrm{B}}T$ and $\sigma_{\mathrm{eff}}$ is calibrated from the fluctuation spectrum. The predicted response satisfies $\widetilde{2H}_{\mathrm{pred}}(q) = \mathcal{T}(q)\widetilde{C}_{0,\mathrm{prot}}(q)$, demonstrating low-$q$ attenuation. **(c)** Real-space linear-response residual (orange curve), $\Delta_{\mathrm{LR}}(r) = \overline{2H}_{\mathrm{MC}}(r) - 2H_{\mathrm{pred}}(r)$ with the seed-level uncertainty (shaded region). **(d)** Angular anisotropy of the sampled mean curvature field, $A(r) = \sqrt{\langle[\overline{2H}(r,\theta) - \overline{2H}(r)]^2\rangle_\theta}$. The small magnitude of $A(r)$ indicates that the response is predominantly radial.

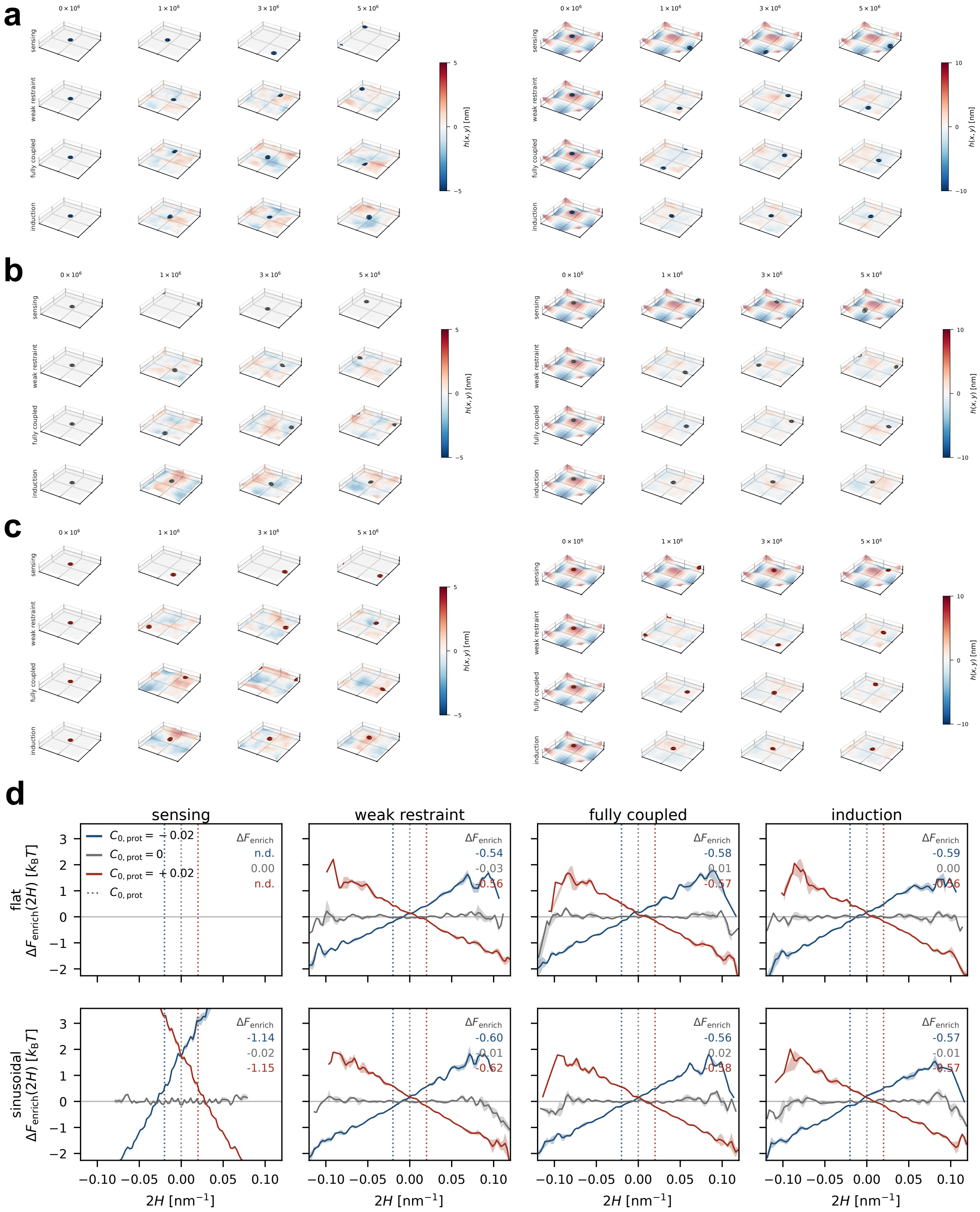


FIG. S9. **Membrane shapes and curvature enrichment across four sampling regimes.** **(a–c)** Snapshots for $C_{0,\mathrm{prot}} = -0.02$, 0, and $+0.02\ \mathrm{nm}^{-1}$, respectively, on flat (left) and sinusoidal (right) backgrounds. Rows show sensing, weak restraint, fully coupled, and induction regimes; columns show $(0, 1, 3, 5) \times 10^6$ MC steps. Spheres mark $\mathbf{R}_p$; dotted rings indicate $\sigma_p = 5$ nm. **(d)** Curvature enrichment, $\Delta F_{\mathrm{enrich}}(2H) = -k_{\mathrm{B}}T \ln[P_{\mathrm{prot}}(2H)/P_{\mathrm{mem}}(2H)] + C$. Colors denote protein curvatures, dotted lines mark $C_{0,\mathrm{prot}}$, and insets report integrated enrichment. Shading indicates $\pm$ SEM across three replicates; “n.d.” denotes insufficient sampling support.

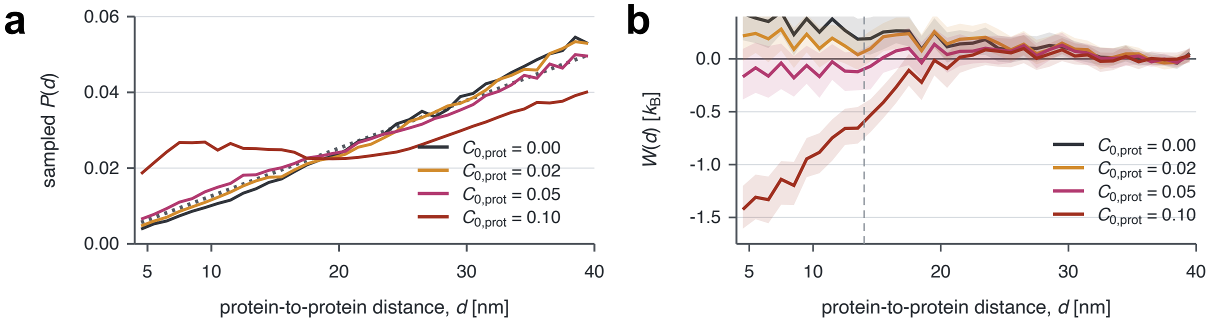


FIG. S10. **Distance-distribution reconstruction and potentials of mean force.** (**a**) Sampled protein–protein distance distributions $P_{\mathrm{sim}}(d)$ reconstructed from the umbrella-sampling windows for $C_{0,\mathrm{prot}} = 0.00$, $0.02$, $0.05$, and $0.10\,\mathrm{nm}^{-1}$. The dotted line denotes the geometric reference distribution $P_0(d)$ generated from uniformly sampled relative positions in the periodic box, subject to $d \geq d_{\min} = 2a_p$. For $d < L/2$, this reference has the radial form $P_0(d) \propto 2\pi d/L^2$. Throughout the umbrella analysis, $d$ denotes the minimum-image center-to-center separation $d_{\mathrm{PBC}}$ between the two protein positions in the projected periodic plane. (**b**) Corresponding Jacobian-corrected potentials of mean force, $W(d) = -k_{\mathrm{B}}T \ln[P_{\mathrm{sim}}(d)/P_0(d)]$, with the large-separation reference set to zero. Shaded regions indicate 95% moving-block-bootstrap intervals, and the vertical dashed line marks the nominal curvature-footprint-overlap distance $d = 2\sigma_p = 14\,\mathrm{nm}$. All calculations use $a_p = 2\,\mathrm{nm}$ and three independent seeds per umbrella window. Convergence of the reconstructed profiles and corrected potentials of mean force is assessed over the complete set of overlapping umbrella windows.

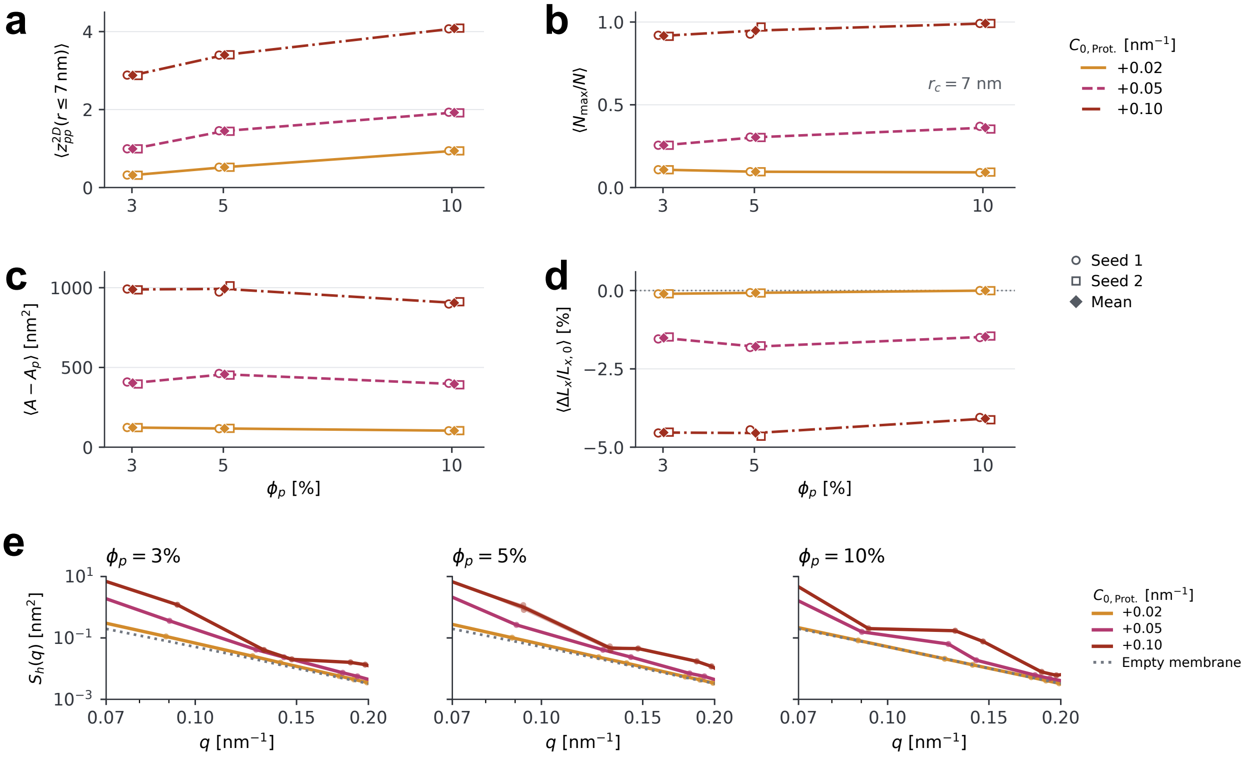


FIG. S11. **Protein-curvature and surface-density dependence of membrane remodeling.** (**a–d**) Quantities plotted against protein area fraction, $\phi_p$: (**a**) mean projected coordination number per protein, $\langle z_{pp}^{2D}(r \leq 7\,\mathrm{nm})\rangle$, obtained by integrating $g_{pp}(r)$ to 7 nm, $z_{pp}^{2D}(r_c) = 2\pi\rho_p \int_0^{r_c} r\, g_{pp}(r)\, dr$; (**b**) largest-cluster fraction, $N_{\max}/N_p$, using a protein separation cutoff $r_c = 7$ nm; and (**c**) mean excess area, $\langle A - A_p\rangle$; and (**d**) relative change in the isotropic projected-box length, $\langle \Delta L_{\mathrm{box}}/L_{\mathrm{box},0}\rangle$, where $L_{\mathrm{box}} = L_x = L_y$. Colors denote protein spontaneous curvature, $C_{0,\mathrm{prot}}$ values. Symbols show the two independent seeds and their means. (**e**) Weighted real-mode height-fluctuation spectrum, $S_h(q)$, for $\phi_p = 3\%$, $5\%$, $10\%$; solid curves correspond to the different $C_{0,\mathrm{prot}}$ values, and the dotted gray curve shows the empty-membrane reference.

### S3. SUPPLEMENTARY TABLES

TABLE S1. **List of Monte Carlo simulations used in this study.** Fixed defaults used in all simulations, unless stated otherwise, are $L_x = L_y = 100$ nm, $dx = dy = 1$ nm, $N_q = 8$, and $\kappa = 20\,k_{\mathrm{B}}T$. Runs using shell-dependent proposal tuning use $q$-dependent widths $s_c(q_s)$, tuned during burn-in and then held fixed during production; scalar-width benchmark runs are identified separately. When all optional terms are enabled, the total energy is $E(\mathbf{X}) = E_{\mathrm{bend}} + E_{\mathrm{area}}^{\mathrm{exc}} + E_{\mathrm{frame}} + E_{\mathrm{area}}^{\mathrm{harm}} + E_{\mathrm{dist}} + E_{\mathrm{mme}} + E_{\mathrm{pme}} + E_{\mathrm{ref}}$. Each simulation set activates only the terms required by its protocol, with the remaining control parameters fixed or set to zero. The membrane metric-measure term $E_{\mathrm{mme}}$ is included in production runs, while the protein metric-measure term $E_{\mathrm{pme}}$ is included for protein simulations when enabled. Protein curvature enters $E_{\mathrm{bend}}$, not as a separate additive energy. The excess-area multiplier term $E_{\mathrm{area}}^{\mathrm{exc}}$ is controlled by the internal real-area multiplier $\sigma$, whereas $E_{\mathrm{frame}}$ is controlled by the frame tension $\tau$. The distance term $E_{\mathrm{dist}}$ restrains the separation of two proteins around a prescribed umbrella distance, and $E_{\mathrm{ref}}$ restrains the membrane height field to a prescribed reference shape. Replicates denote independent trajectories generated with distinct random-number seeds under identical physical parameters.

| Simulation set | Varied condition | Rep.; MC steps | Other parameters and observables |
| --- | --- | --- | --- |
| Fourier MC | Sinusoidal initial shape; sample $c_a$ | 1 rep.; $5 \times 10^6$ | harmonic area control with $A_0 = A[h_0]$ |
| $s_c$ benchmark | single-coeff. move width, $s_c$ scans | 7+3; $2 \times 10^4$ | Selected $s_c = 0.022$ nm. |
| | $q$-shell move width, $s_c$ scans | 7+4; $2 \times 10^4$ | Selected $s_c = 0.006$ nm. |
| | global move width, $s_c$ scans | 7+5; $2 \times 10^4$ | Selected $s_c = 4.5 \times 10^{-4}$ nm. |
| $s_c(q_s)$ tuning | Single-coefficient moves | 3 ; $0.5 \times 10^6$ | initial shell multiplier 1; tuning time $0.1 \times 10^6$ |
| | | | $f^\star = 0.5$; $\gamma = 0.25$ |
| | | | width update $m(q_s) \leftarrow m(q_s) \exp\{\gamma[f(q_s) - f^\star]\}$ |
| | | | with bounds $0.05 \leq m(q_s) \leq 20$. |
| Fixed $s_c$ vs. $s_c(q_s)$ | Autocorrelation; all $\{c_a\} = 120$ | $2 \times 3$; $3 \times 10^6$ | $N_q = 6$; $10^6$-step burn-in |
| Flat membrane | $\sigma = 0$ | 3; $5 \times 10^6$ | Small-slope $S_h(q)$ validation. |
| | $\sigma = 0.25\ k_{\mathrm{B}}T\,\mathrm{nm}^{-2}$ | 3; $5 \times 10^6$ | $\sigma q^2$ validation. |
| DOS validation | $T_{\mathrm{MC}}/T_0 = 0.75$ | 3; $3 \times 10^6$ | WHAM DOS collapse over 2–3 $\times 10^6$. |
| | $T_{\mathrm{MC}}/T_0 = 1.0$ | 3; $3 \times 10^6$ | Same as above. |
| | $T_{\mathrm{MC}}/T_0 = 1.25$ | 3; $3 \times 10^6$ | Same as above. |
| | $T_{\mathrm{MC}}/T_0 = 1.5$ | 3; $3 \times 10^6$ | Same as above. |
| | $T_{\mathrm{MC}}/T_0 = 1.75$ | 3; $3 \times 10^6$ | Same as above. |
| | $T_{\mathrm{MC}}/T_0 = 2.0$ | 3; $3 \times 10^6$ | Same as above. |
| | $T_{\mathrm{MC}}/T_0 = 2.25$ | 3; $3 \times 10^6$ | Same as above. |
| | $T_{\mathrm{MC}}/T_0 = 2.5$ | 3; $3 \times 10^6$ | Same as above. |
| | $T_{\mathrm{MC}}/T_0 = 2.75$ | 3; $3 \times 10^6$ | Same as above. |
| | $T_{\mathrm{MC}}/T_0 = 3.0$ | 3; $3 \times 10^6$ | Same as above. |
| Excess-area response | $\epsilon_A^{\mathrm{target}} = 0$ | 3; $1 \times 10^6$ | $\sigma = 0$; unrestrained thermal baseline. |
| | $\epsilon_A^{\mathrm{target}} = 0.025$ | 3; $1 \times 10^6$ | $\sigma = 0$; $E_{\mathrm{area}}^{\mathrm{harm}}$; $K_A = 61\,k_{\mathrm{B}}T\,\mathrm{nm}^{-2}$. |
| | $\epsilon_A^{\mathrm{target}} = 0.05$ | 3; $1 \times 10^6$ | $\sigma = 0$; $E_{\mathrm{area}}^{\mathrm{harm}}$; $K_A = 61\,k_{\mathrm{B}}T\,\mathrm{nm}^{-2}$. |
| | $\epsilon_A^{\mathrm{target}} = 0.10$ | 3; $1 \times 10^6$ | $\sigma = 0$; $E_{\mathrm{area}}^{\mathrm{harm}}$; $K_A = 61\,k_{\mathrm{B}}T\,\mathrm{nm}^{-2}$. |
| | $\epsilon_A^{\mathrm{target}} = 0.20$ | 3; $1 \times 10^6$ | $\sigma = 0$; $E_{\mathrm{area}}^{\mathrm{harm}}$; $K_A = 61\,k_{\mathrm{B}}T\,\mathrm{nm}^{-2}$. |
| $C_{0,\mathrm{mem}}$ response | $C_{0,\mathrm{mem}} = 0$ | 3; $1 \times 10^6$ | $\sigma = 0$; $\epsilon_A^{\mathrm{target}} = 0.10$; $K_A = 61\,k_{\mathrm{B}}T\,\mathrm{nm}^{-2}$. |
| | $C_{0,\mathrm{mem}} = \pm 0.005\ \mathrm{nm}^{-1}$ | 3+3; $1 \times 10^6$ | $\sigma = 0$; $\epsilon_A^{\mathrm{target}} = 0.10$; $K_A = 61\,k_{\mathrm{B}}T\,\mathrm{nm}^{-2}$. |
| | $C_{0,\mathrm{mem}} = \pm 0.010\ \mathrm{nm}^{-1}$ | 3+3; $1 \times 10^6$ | $\sigma = 0$; $\epsilon_A^{\mathrm{target}} = 0.10$; $K_A = 61\,k_{\mathrm{B}}T\,\mathrm{nm}^{-2}$. |
| | $C_{0,\mathrm{mem}} = \pm 0.020\ \mathrm{nm}^{-1}$ | 3+3; $1 \times 10^6$ | $\sigma = 0$; $\epsilon_A^{\mathrm{target}} = 0.10$; $K_A = 61\,k_{\mathrm{B}}T\,\mathrm{nm}^{-2}$. |
| Shape relaxation | flat | 3; $5 \times 10^6$ | $\epsilon_A^{\mathrm{target}} = 0.10$; $\sigma = 0$; max $\lvert h_0 \rvert = 10$ nm. |
| | sinusoidal | 3; $5 \times 10^6$ | $\epsilon_A^{\mathrm{target}} = 0.10$; $\sigma = 0$; max $\lvert h_0 \rvert = 10$ nm. |
| | saddle | 3; $5 \times 10^6$ | $\epsilon_A^{\mathrm{target}} = 0.10$; $\sigma = 0$; max $\lvert h_0 \rvert = 10$ nm. |
| | Gaussian | 3; $5 \times 10^6$ | $\epsilon_A^{\mathrm{target}} = 0.10$; $\sigma = 0$; max $\lvert h_0 \rvert = 10$ nm. |
| | ridge | 3; $5 \times 10^6$ | $\epsilon_A^{\mathrm{target}} = 0.10$; $\sigma = 0$; max $\lvert h_0 \rvert = 10$ nm. |
| Shape restrained | flat | 3; $5 \times 10^6$ | $\epsilon_A^{\mathrm{target}} = 0.10$; $k_{\mathrm{ref}} = 0.001$ for $E_{\mathrm{ref}}$. |
| | sinusoidal | 3; $5 \times 10^6$ | $\epsilon_A^{\mathrm{target}} = 0.10$; $k_{\mathrm{ref}} = 0.001$ for $E_{\mathrm{ref}}$. |
| | saddle | 3; $5 \times 10^6$ | $\epsilon_A^{\mathrm{target}} = 0.10$; $k_{\mathrm{ref}} = 0.001$ for $E_{\mathrm{ref}}$. |
| | Gaussian | 3; $5 \times 10^6$ | $\epsilon_A^{\mathrm{target}} = 0.10$; $k_{\mathrm{ref}} = 0.001$ for $E_{\mathrm{ref}}$. |
| | ridge | 3; $5 \times 10^6$ | $\epsilon_A^{\mathrm{target}} = 0.10$; $k_{\mathrm{ref}} = 0.001$ for $E_{\mathrm{ref}}$. |

TABLE S2. **Protein-containing Monte Carlo simulations used in this study.** Protein positions are fixed or sampled according to the sensing, induction, restraint, two-protein, or many-protein protocol. The available energy decomposition is $E(\mathbf{X}) = E_{\mathrm{bend}} + E_{\mathrm{area}}^{\mathrm{exc}} + E_{\mathrm{frame}} + E_{\mathrm{area}}^{\mathrm{harm}} + E_{\mathrm{dist}} + E_{\mathrm{mme}} + E_{\mathrm{pme}} + E_{\mathrm{ref}}$, with only protocol-relevant terms enabled. Protein curvature enters $E_{\mathrm{bend}}$; $E_{\mathrm{mme}}$ and $E_{\mathrm{pme}}$ provide the membrane and protein metric-measure correction terms. The excess-area multiplier is controlled by $\sigma$, while $E_{\mathrm{frame}} = -\tau A_p$ is included for the two-protein umbrella sampling and many-protein simulations with $\tau = 0$ and explicit isotropic projected-area moves enabled. $E_{\mathrm{dist}}$ restrains the two-protein separation around an umbrella distance, and $E_{\mathrm{ref}}$ restrains the membrane to a reference shape. The listed $\phi_p$ values are nominal core-area fractions, $\phi_p = N_p \pi a_p^2 / A_{p,0}$, based on the initial projected area; instantaneous area fractions vary when the projected box fluctuates. $k_{\mathrm{ref}} = 0.001$ only for the weak-restraint protocol; $k_{\mathrm{ref}} = 0$ for sensing, induction, and fully coupled unrestrained runs. Replicates are independent trajectories generated with distinct random seeds.

| Simulation set | Varied condition | Rep.; MC steps | Other parameters and observables |
| --- | --- | --- | --- |
| Protein Modeling | Fixed localized isotropic field | $30 \times 3$; $5 \times 10^6$ | Annular response $2H(r)$ and attenuation |
| | $C_{0,\mathrm{prot}}$=[-0.02, 0 ,+0.02 ,+0.04, +0.08] | 5 values | $N_p = 1$; effect of peak curvature |
| | $\sigma_p$=[3, 5, 7] | 3 values | $N_p = 1$; effect of decay length |
| | $\epsilon_A^{\mathrm{target}}$=[0.01, 0.001] | 2 values; | $N_p = 1$; effect of excess available area |
| Curvature coupling | sampled deg. of freedom; $\{c_a\}, \mathbf{R}_p$ | $24 \times 3$; $5 \times 10^6$ | $\sigma = 0.61\, k_{\mathrm{B}}T\, \mathrm{nm}^{-2}$, and $K_A = 61\, k_{\mathrm{B}}T\, \mathrm{nm}^{-2}$ |
| | sensing–induction spectrum | 4 regimes | $N_p = 1$; $\sigma_p = 5$ nm; $k_{\mathrm{ref}} = 0.001$ ($E_{\mathrm{ref}}$ active). |
| | $C_{0,\mathrm{prot}} = [-0.02, 0, +0.02]$ $\mathrm{nm}^{-1}$ | 3 curvatures | $N_p = 1$; $\sigma_p = 5$ nm. |
| | background: [flat, sinusoidal] | 2 shapes | $N_p = 1$; $\sigma_p = 5$ nm. |
| Umbrella sampling | PMF computation | $148 \times 3; 3 \times 10^6$ | $N_p = 2$; 37 wind.; $d_0 = 4, 5, \ldots, 40$ nm; $\tau = 0$. |
| | $C_{0,\mathrm{prot}} = [0, 0.02, 0.05, 0.10]$ $\mathrm{nm}^{-1}$ | 4 curvatures | $k_d = 1\, k_{\mathrm{B}}T\, \mathrm{nm}^{-2}$; $a_p = 2$ nm; $\sigma_p = 7$ nm. |
| Collective remodeling | $\phi_p = 0\%$; $N_p = 0$ | $1 \times 2$; $20 \times 10^6$ | $C_{0,\mathrm{prot}} = 0$; $a_p = 2$ nm; $\sigma_p = 7$ nm; $\tau = 0$. |
| | $\phi_p = 3\%$; $N_p = 24$ | $3 \times 2$; $20 \times 10^6$ | $C_{0,\mathrm{prot}} = [0.02, 0.05, 0.10]$ $\mathrm{nm}^{-1}$. |
| | $\phi_p = 5\%$; $N_p = 40$ | $3 \times 2$; $20 \times 10^6$ | $C_{0,\mathrm{prot}} = [0.02, 0.05, 0.10]$ $\mathrm{nm}^{-1}$. |
| | $\phi_p = 10\%$; $N_p = 80$ | $3 \times 2$; $20 \times 10^6$ | $C_{0,\mathrm{prot}} = [0.02, 0.05, 0.10]$ $\mathrm{nm}^{-1}$. |
